# Human Tissue-Informed Physiologically Based Pharmacokinetic Models of Aztreonam and Avibactam: Development and Evaluation Against Systemic and Tissue Data

**DOI:** 10.64898/2026.12.02.770863

**Authors:** Lu Han, Yang Liu, Jack F. Klem, Shivali Kapoor, Jimmy Tangchittsumran, Rae Zhu, Sarah J. Dinardo, Brian T. Tsuji

## Abstract

**Background/Objectives:** Aztreonam–avibactam (ATM-AVI) is used to treat infections caused by metallo-β-lactamase-producing Gram-negative bacteria, but human data on its exposure at the site of infection are sparse, and no whole-body physiologically based pharmacokinetic (PBPK) model of the combination has been informed by human tissue data. This study aimed to develop human tissue-informed PBPK models of ATM and AVI and to evaluate them against systemic and tissue pharmacokinetic data.

**Methods:** Published pharmacokinetic studies were identified by structured PubMed searches. Whole-body PBPK models were developed in PK-Sim®. Plasma data (34 ATM and 45 AVI profiles) were divided into training and test datasets, and renal elimination parameters were fitted using only training profiles; tissue distribution parameters were then calibrated to human tissue and body-fluid data using prespecified matrix-to-model mappings, with all tissue observations used for calibration. Performance was assessed using fold-error metrics and a prespecified 2-fold comparison interval, and a local sensitivity analysis was performed.

**Results:** Plasma concentrations were predicted with absolute average fold errors (AAFE) of 1.28 (ATM) and 1.23 (AVI), with 94.0% and 97.2% of predictions within 2-fold and similar performance in the training and test datasets. After calibration, 81.4% of 86 ATM observations from 16 tissue or body-fluid datasets were within 2-fold (AAFE 1.62); blister fluid, cerebrospinal fluid (CSF) and bronchial secretions were well described (AAFE 1.06–1.22), whereas sparse bone, fat and liver data showed wide scatter. For AVI, all 20 epithelial lining fluid (ELF) and CSF observations were within 1.5-fold (pooled AAFE 1.20). Exposure was most sensitive to fraction unbound, renal filtration capacity and the tissue-specific partition coefficients and, for the central nervous system outputs, to lipophilicity and blood–brain barrier permeability.

**Conclusions:** The ATM and AVI PBPK models reproduced most systemic concentrations within 2-fold and, after calibration, described the available human tissue data with matrix-dependent agreement. They therefore provide a basis for predicting site-specific exposure. Because tissue data were used for calibration rather than independent validation, predictions for tissues with few or no human observations should be regarded as supportive or exploratory.

## 1. Introduction

Metallo-β-lactamases (MBLs), including NDM, VIM and IMP enzymes, hydrolyse almost all β-lactams, including the carbapenems, and are not inhibited by avibactam, vaborbactam or relebactam. Their spread among Enterobacterales and *Pseudomonas aeruginosa* has left few active options, and the remaining agents, such as the polymyxins and aminoglycosides, are limited by nephrotoxicity and modest efficacy. Carbapenem-resistant Enterobacterales are classified as a critical priority in the 2024 World Health Organization Bacterial Priority Pathogens List [1].

Aztreonam (ATM) is a monobactam that is stable to hydrolysis by MBLs, but it is inactivated by the extended-spectrum β-lactamases, AmpC enzymes and serine carbapenemases, which are frequently co-produced by MBL-producing isolates. Avibactam (AVI) inhibits these serine β-lactamases and thereby restores ATM activity. Before a fixed-dose product was available, the combination was given as ceftazidime-avibactam plus separately dosed ATM, an approach recommended in current treatment guidance [2]. The fixed-dose combination ATM-AVI (Emblaveo®) was approved in the European Union in April 2024 for complicated intra-abdominal infection, hospital-acquired and ventilator-associated pneumonia (HAP/VAP), complicated urinary tract infection and infections with limited treatment options [3], and in the United States in February 2025 for complicated intra-abdominal infection. The approved regimen, a 2 g/0.67 g loading dose followed by 1.5 g/0.5 g every 6 h as 3-h infusions in patients with creatinine clearance above 50 mL/min, was supported by population pharmacokinetic (PK) modelling and probability of target attainment (PTA) analysis [4] and by the Phase 3 REVISIT and ASSEMBLE trials [5,6].

ATM antibacterial activity is associated with the fraction of time that unbound concentrations exceed the minimum inhibitory concentration (MIC), whereas AVI β-lactamase inhibition is associated with the fraction of time that unbound concentrations exceed a threshold concentration (CT) [4]. Joint exposure to both components at the infection site is therefore relevant, yet dose selection for ATM-AVI was based on plasma exposure. The PTA analysis supporting the approved regimen was performed for plasma in patients with complicated intra-abdominal infection [4], and human data at the sites the product is used to treat are sparse. Penetration of IV ATM into epithelial lining fluid (ELF) has not been studied clinically; only bronchial secretion data are available [3]. For AVI, human ELF and cerebrospinal fluid (CSF) data come mainly from studies with ceftazidime-avibactam [7–9]. Most other tissue data are tissue-homogenate concentrations from surgical patients, which mix interstitial and intracellular water and do not directly represent the extracellular exposure relevant to β-lactams. Whether the approved regimen achieves adequate exposure at each infection site is therefore uncertain, a question of particular clinical interest in HAP/VAP, where REVISIT reported lower cure rates than in complicated intra-abdominal infection, without establishing an exposure-related cause [5].

Whole-body physiologically based pharmacokinetic (PBPK) models represent drug distribution into the interstitial and intracellular spaces of individual organs and can therefore make use of heterogeneous human tissue data for calibration and evaluation and predict exposure at sites where no observations exist. Published ATM PBPK models have addressed systemic exposure in renal impairment [10] or tissue partitioning across animal species [11], and AVI has been described with a minimal PBPK model of renal interstitial exposure [12]; no whole-body PBPK model of the combination has been informed by human tissue data. The objectives of this study were therefore (1) to develop whole-body PBPK models of ATM and AVI from published human systemic pharmacokinetic data; (2) to calibrate and evaluate their tissue distribution against human tissue and body-fluid data using prespecified matrix-to-model mappings; and (3) to identify, by local sensitivity analysis, the parameters that determine systemic and site-specific exposure. The application of the models to site-specific probability of target attainment and dose selection is reported in a companion manuscript (in preparation).

## 2. Materials and Methods

### 2.1. Study Design and Data Sources

Whole-body PBPK models of aztreonam (ATM) and avibactam (AVI) were developed in four stages (**Figure 1**): (i) identification and extraction of published systemic and tissue pharmacokinetic data; (ii) development of a systemic model for each drug, with profile-level training/test allocation and renal parameter estimation restricted to training profiles; (iii) calibration of tissue distribution against human tissue and body-fluid data, using matrix-to-model mappings specified in advance; and (iv) assessment of model performance with a local sensitivity analysis. Systemic elimination parameters were fixed before tissue-specific calibration, preventing tissue fitting from directly adjusting clearance parameters. Virtual-population simulations of target attainment are reported in the companion manuscript.

**Figure 1.**
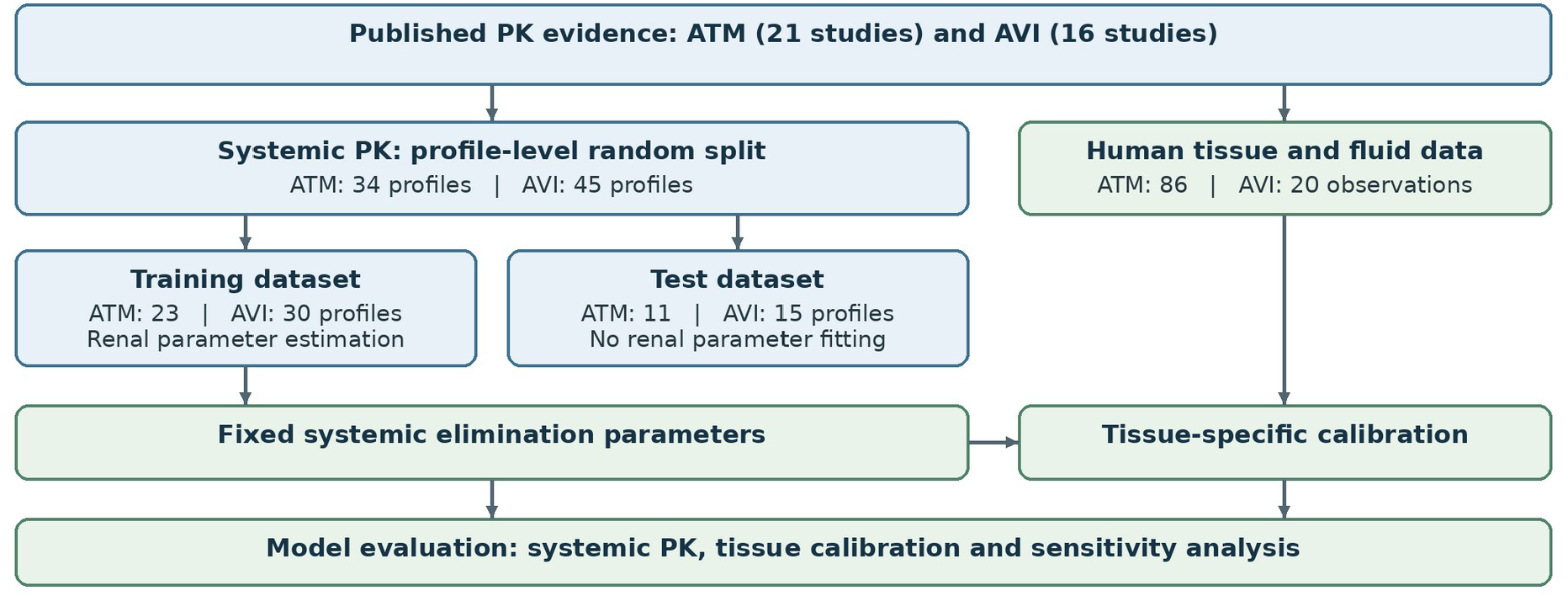
Overall study workflow, including profile-level training/test allocation, training-only renal parameter estimation and calibration using all available human tissue observations. ATM log P was estimated before the split (Table 1). ATM, aztreonam; AVI, avibactam; Kp, tissue partition coefficient; PK, pharmacokinetic.

Pharmacokinetic studies were identified by separate PubMed searches for each compound. For ATM, the search was (“Aztreonam”[tiab] OR Aztreonam[tiab] OR Azthreonam[tiab] OR “Az-threonam”[tiab] OR “Az threonam”[tiab] OR Azactam[tiab] OR “SQ-26,776”[tiab] OR “SQ 26,776”[tiab] OR SQ26,776[tiab] OR Urobactam[tiab]) AND (pharmacokinetic*[tiab] OR pharmacokinetics[tiab] OR PK[tiab]). For AVI, it was (”Avibactam”[tiab] OR “NXL 104”[tiab] OR “NXL-104”[tiab] OR “NXL104”[tiab]) AND (pharmacokinetic*[tiab] OR pharmacokinetics[tiab] OR PK[tiab]). Reference lists of relevant studies and reviews were also screened, and targeted searches were added when further tissue concentration data were needed.

Eligible studies reported plasma or serum concentration–time data, pharmacokinetic parameters derived from measured concentrations, urinary recovery, or concentrations in tissues or body fluids after systemic administration. Studies in which AVI was given with another antibacterial agent were included when AVI doses and concentrations were identifiable, whereas reviews, simulation-only reports and studies without extractable observed data were excluded. The systemic models were based on healthy-adult studies. Because both drugs are eliminated mainly unchanged by the kidneys, tissue studies in surgical or other patients without reported renal impairment were also included, and their paired plasma or serum data were evaluated together with the healthy-volunteer data. Studies in children or in patients with renal impairment, renal replacement therapy, extracorporeal support or other conditions altering renal clearance were not used for the baseline models. Human tissue data were used preferentially; nonhuman data were retained only as supportive evidence.

Concentration–time data were extracted from tables or digitized from figures, together with dose, route, infusion duration, sampling times, population characteristics, renal function, matrix and analytical method. Group means or medians were used as reported, without reconstructing individual observations. Concentrations in µmol/L were converted to mg/L, and tissue concentrations in µg/g or mg/kg were expressed as µg/mL assuming a tissue density of 1 g/mL. Each observed matrix was mapped to a model output before parameter estimation: plasma or serum to the corresponding plasma output; blister fluid to skin interstitial fluid; cerebrospinal fluid (CSF), as a surrogate for CNS extracellular fluid, to unbound brain interstitial fluid; prostate tissue to the gonads compartment; surgical tissue homogenates to the corresponding organ tissue concentration; synovial fluid to bone interstitial fluid; and bronchial secretions, as a surrogate, to lung interstitial fluid, because the standard model has no airway-secretion compartment. Bile, sputum, cavity fluids and other matrices without a defensible model counterpart were not fitted.

### 2.2. PBPK Model Development

Models were built in PK-Sim® 12 Update 3 (version 12.3, build 173; Open Systems Pharmacology Suite) using the standard whole-body structure, with vascular, interstitial and intracellular spaces in each organ. Simulations and diagnostics were run in R 4.5.2 with the ospsuite package (version 12.4.3), and figures were produced in Python 3.13 with matplotlib 3.11. Compound parameters were taken from the literature or databases where available; parameters that were unavailable, or that were needed to reconcile the model with the observed human data, were estimated with the PK-Sim Parameter Identification module, using the Levenberg–Marquardt algorithm (MPFit; maximum 200 iterations; relative convergence tolerances of 10⁻³ for the sum of squares and 10⁻⁶ for the parameters) to minimize the sum of squared residuals between log-transformed observed and simulated concentrations, with equal weights for all observations; urinary excretion data were fitted on the linear scale. Tissue-specific overrides were introduced only when the baseline prediction did not reproduce an observed matrix and the adjustment had a biological interpretation, and one value was used across studies of the same tissue unless the matrix or population justified an exception.

The ATM model was developed from plasma or serum concentration–time data and renal-disposition data covering single and repeated doses and different infusion durations. Key inputs were a log P of −3.01 and a plasma fraction unbound of 0.44 (serum protein binding 56%) [13]; the full input set, including ionization constants and solubility [14], is given in **Table 1**. Elimination was represented mainly by glomerular filtration (GFR fraction 0.927) and first-order tubular secretion (5.16 L/h). The GFR fraction and tubular secretion rate were estimated using only the training dataset and subsequently fixed for all simulations. Tissue-specific distribution parameters were calibrated separately using all available human tissue and body-fluid observations. Minor nonrenal elimination was represented by effective hepatic (0.12 mL/min/kg) and biliary (0.18 mL/min/kg) plasma clearances, applied to all simulations. The fitted elimination parameters were checked against published mass-balance and renal-handling data, including the predominance of unchanged urinary recovery and the contribution of both filtration and active secretion [17,18].

**Table 1.** Key physicochemical and PBPK parameters used in the aztreonam model.

| **Parameters** | **Unit** | **Value** | **Reference** |
|---|---|---|---|
| Molecular weight | g/mol | 435.43 | DrugBank [14]; Marchand et al. [19] |
| log P<sub>o</sub>:*w* | / | -3.01 | DrugBank/ChemAxon [14,20]; Marchand et al. [19]<sup>a</sup> |
| f<sub>u</sub>, plasma | / | 0.44 | Swabb and Sugerman [21]<sup>b</sup> |
| Plasma binding protein | / | Albumin | Model selection<sup>c</sup> |
| pK<sub>a</sub> site 1 | / | Not represented | TGA [22]; literature value -0.70<sup>d</sup> |
| pK<sub>a</sub> site 2 (acid) | / | 2.75 | TGA [22] |
| pK<sub>a</sub> site 3 (base) | / | 3.91 | TGA [22] |
| Solubility | mg/mL | 0.0429 at pH 7.4 | DrugBank [14]<sup>e</sup> |
| GFR fraction | / | 0.927 | Optimized<sup>f</sup> |
| Tubular secretion | L/h | 5.16 | Optimized<sup>f</sup> |
| Hepatic plasma clearance | mL/min/kg | 0.12 | Literature-informed<sup>g</sup> |
| Biliary plasma clearance | mL/min/kg | 0.18 | Optimized / mass-balance-informed<sup>g</sup> |
| Renal elimination | / | Glomerular filtration + tubular secretion | Swabb et al. [18] |
| Partition coefficients | / | Tissue-specific calibrated | **Table S1**<sup>h</sup> |
| Endothelial permeabilities | / | Tissue-specific calibrated | **Table S1**<sup>h</sup> |

log P<sub>o</sub>:*w*—log octanol–water partition coefficient; f<sub>u</sub>, plasma—fraction unbound in plasma; pK<sub>a</sub>—acid dissociation constant; GFR—glomerular filtration rate.
<sup>a</sup> Estimated by parameter identification against the plasma profiles available early in model development, before the training/test split, starting from the ChemAxon/DrugBank prediction (approximately −3.1), and fixed for all subsequent simulations; a regulatory value of −0.66 has also been reported. <sup>b</sup> Derived from the mean serum protein binding of 56% in the aztreonam prescribing information [13]. <sup>c</sup> Albumin was used as the PK-Sim binding partner. <sup>d</sup> The literature value of −0.70 could not be entered because PK-Sim does not accept negative pK<sub>a</sub> values. <sup>e</sup> DrugBank value; an aqueous solubility of approximately 10 mg/mL near the isoelectric pH has also been reported [23]. Solubility does not affect intravenous simulations. <sup>f</sup> Estimated using only the training dataset with the PK-Sim Parameter Identification module and subsequently fixed for all simulations. <sup>g</sup> Effective model inputs: hepatic clearance was literature-informed, and biliary clearance was tuned to the minor fecal recovery of unchanged aztreonam. <sup>h</sup> Reported in Supplementary **Table S1**.

The AVI model was developed independently from healthy-adult plasma data covering single and multiple intravenous doses, including studies with different β-lactam partners. AVI was represented as an acid with a predicted log P of −1.80 and a plasma fraction unbound of 0.93, reflecting its low protein binding [24]; the full input set is given in **Table 2**. Renal elimination comprised glomerular filtration of the unbound fraction (GFR fraction 1.0) and first-order tubular secretion, estimated at 9.42 L/h by parameter identification against the training dataset and applied to all simulations. Hepatic metabolism was not included because human mass-balance data indicate negligible metabolism and predominantly unchanged urinary excretion [25]. ELF and CSF data were introduced only after the systemic model had been established.

**Table 2.** Key physicochemical and PBPK parameters used in the avibactam model.

| **Parameters** | **Unit** | **Value** | **Reference** |
|---|---|---|---|
| Molecular weight | g/mol | 265.25 | PubChem [26] |
| log P<sub>o</sub>:*w* | / | -1.80 | PubChem [26]<sup>a</sup> |
| f<sub>u</sub>, plasma | / | 0.93 | AVYCAZ label [24] |
| Plasma binding protein | / | Unknown | Assumption<sup>b</sup> |
| pK<sub>a</sub> (Acid) | / | 0.00 (predicted -1.98) | DrugBank/ChemAxon [14,20]<sup>a</sup> |
| Solubility | mg/L | 10,000 at pH 7.2 | Cayman Chemical [27]<sup>c</sup> |
| Solubility gain per charge | / | 1000 | Assumption<sup>c</sup> |
| GFR fraction | / | 1.00 | Assumption<sup>d</sup> |
| Tubular secretion | L/h | 9.42 | Optimized<sup>e</sup> |
| Specific tubular secretion | 1/min | 0.36 | PK-Sim calculated<sup>e</sup> |
| Hepatic metabolism | / | None / negligible | Vishwanathan et al. [25] |
| Renal elimination | / | Glomerular filtration + tubular secretion | Vishwanathan et al. [25] |
| Partition coefficients | / | PK-Sim Standard | Tissue-specific overrides<sup>f</sup> |
| Endothelial permeability | / | PK-Sim calculated | Tissue-specific overrides<sup>g</sup> |

log P<sub>o</sub>:*w*—log octanol–water partition coefficient; f<sub>u</sub>, plasma—fraction unbound in plasma; pK<sub>a</sub>—acid dissociation constant; GFR—glomerular filtration rate.
<sup>a</sup> Predicted physicochemical value rather than an experimental measurement. <sup>b</sup> The specific predominant plasma binding protein has not been experimentally characterized; “Unknown” was therefore used in PK-Sim. <sup>c</sup> Solubility was reported for avibactam sodium in PBS (pH 7.2) and is approximate; solubility-related settings are not expected to materially affect intravenous simulations. <sup>d</sup> The unbound fraction was assumed to undergo full glomerular filtration, with active secretion represented separately. <sup>e</sup> Estimated with the PK-Sim Parameter Identification module against the training dataset and applied to all simulations; the corresponding specific tubular secretion rate (0.36 min<sup>−1</sup>) was calculated internally by PK-Sim. <sup>f</sup> Tissue-specific interstitial:plasma overrides were 0.40 for lung and 0.05 for brain; other tissues retained the PK-Sim-calculated value (0.92). <sup>g</sup> Brain endothelial permeability was fitted to the CSF data (2.5 × 10<sup>−9</sup> cm/min) and used in all simulations. Lung endothelial permeability was fitted to the ELF data (5 × 10<sup>−6</sup> cm/min) and retained in all simulations of the final AVI model.

### 2.3. Tissue Calibration

For ATM, the baseline whole-body predictions were compared with each human tissue and body-fluid dataset before any local adjustment; tissue-specific interstitial and intracellular partition coefficients and endothelial permeabilities were then fitted where the data required them. For AVI, most interstitial/plasma partition coefficients were retained at the PK-Sim mechanistic value (approximately 0.92), and overrides were limited to compartments with direct human site data. Total interstitial concentrations were compared with sampled extracellular matrices such as ELF, and unbound interstitial outputs were evaluated separately as a sensitivity analysis of the concentration definition. Final tissue parameters and their sources are given in Supplementary **Tables S1 and S2**.

### 2.4. Model Evaluation and Sensitivity Analysis

Systemic and tissue observations were evaluated separately. Predicted profiles were compared visually with the observed data, and predictions at each observed sampling time, obtained by linear interpolation, were compared with the observations in predicted-versus-observed plots with 1.25-, 1.5- and 2-fold limits. Performance was summarized with the average fold error (AFE), the absolute average fold error (AAFE) and the root mean squared error (RMSE):

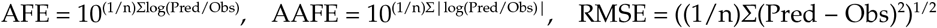

where Pred and Obs are the predicted and observed concentrations and *n* is the number of observations. AFE indicates systematic bias and AAFE the overall magnitude of deviation; the percentages of predictions within 1.25-, 1.5- and 2-fold were also calculated, with 2-fold as the prespecified comparison interval. Model performance was interpreted using the fold-error metrics, the proportion of concentrations within this interval, and AUC and Cmax ratios rather than a single pass/fail threshold [28,29]. Tissue metrics were calculated per matrix and pooled by compound. Cross-sectional surgical samples were evaluated as individual observations against the population-representative simulation, and values reported as zero or below the limit of quantification were excluded from fold-error calculations. Plasma profiles were randomly allocated, at the level of the individual profile, to a training dataset (approximately two-thirds; ATM 23 of 34 and AVI 30 of 45 profiles) and a test dataset (approximately one-third; ATM 11 and AVI 15 profiles) using a Python script. Renal elimination parameters were estimated using training profiles only. Because allocation was by profile rather than by study, profiles from the same study could appear in both datasets; ATM log P had been estimated before this split (Table 1). For profiles with at least three observations, predicted/observed ratios of AUC (linear trapezoidal rule over the observed sampling window) and *C*_max_ (highest concentration at the observed sampling times) were summarized as geometric means.

A local sensitivity analysis was performed with the PK-Sim® sensitivity tool, varying each parameter individually by ±5% and ±10% around its final value. The sensitivity coefficient was calculated as *S* = (ΔPK/PK)/(Δ*p*/*p*) and averaged over the perturbation steps for AUC_inf_, *C*_max_ and the concentration at the end of the simulation (*C*_tEnd_); for the ATM CSF output, the AUC over the simulated interval was used instead of AUC_inf_ because its terminal phase could not be extrapolated reliably. For ATM, plasma sensitivity was assessed for the highest single-dose regimen (4 g IV bolus [15]) and tissue sensitivity for the output mapped to each observed matrix (**Table 3**); for AVI, the plasma, ELF (lung interstitial) and CSF (unbound brain interstitial) outputs were assessed in single-dose simulations of the corresponding studies (600 mg as a 1-h infusion for plasma; 500 mg as a 2-h infusion for ELF and CSF), each run over 24 h. Study-design inputs were excluded, and physiological inputs that duplicated a process parameter were reported once through that parameter. Parameters with |*S*| ≥ 0.5 for AUC or *C*_max_ in any output are presented in the main text and those with 0.1 ≤ |*S*| < 0.5 in the Supplementary Materials; *C*_tEnd_ coefficients were interpreted qualitatively. Because log P is negative for both drugs (ATM −3.01; AVI −1.80), a positive perturbation corresponds to lower lipophilicity, and because it is a logarithmic input, a 10% change represents a larger change on the linear scale than for other parameters.

**Table 3.** Human tissue and biological-fluid datasets, mapped PK-Sim outputs and calibration performance of the aztreonam and avibactam PBPK models.

| **Study** | **Regimen** | **Observed matrix** | **PK-Sim output** | ***n*** | **AAFE** | **AFE** | **Within 2-fold (%)** |
|---|---|---|---|---|---|---|---|
| ***Aztreonam*** |  |  |  |  |  |  |  |
| Beam et al., 1986 [39] | 2 g IV | Skeletal muscle | Muscle, tissue | 5 | 1.15 | 0.90 | 100 |
|  |  | Sternum | Bone, tissue | 4 | 1.44 | 0.92 | 100 |
|  |  | Ovary | Gonads, tissue | 2 | 1.51 | 0.66 | 100 |
|  |  | Myometrium | Gonads, tissue | 2 | 1.29 | 0.78 | 100 |
| Condon et al., 1986 [38] | 2 g IV | Skeletal muscle | Muscle, tissue | 3 | 1.61 | 0.82 | 66.7 |
|  |  | Fat | Fat, tissue | 3 | 2.40 | 1.31 | 33.3 |
|  |  | Liver | Liver, tissue | 2 | 3.90 | 1.99 | 50.0 |
|  |  | Small intestine | Small intestine, tissue | 3 | 1.61 | 0.62 | 66.7 |
|  |  | Large intestine | Large intestine, tissue | 2 | 1.16 | 0.93 | 100 |
| Wise et al., 1982 [33] | 1 g IV | Blister fluid | Skin, interstitial | 9 | 1.06 | 1.03 | 100 |
| Duma et al., 1984 [32] | 2 g IV | CSF (non-inflamed) | Brain, interstitial unbound | 6 | 1.22 | 0.87 | 100 |
| Boccazzi et al., 1989 [42] | 2 g IV, repeated | Bronchial secretion | Lung, interstitial | 4 | 1.22 | 1.22 | 100 |
| Madsen et al., 1984 [36] | 1 g IM | Prostate | Gonads, tissue | 7 | 1.77 | 0.76 | 71.4 |
| Whitby et al., 1989 [43] | 1 g IV | Prostate | Gonads, tissue | 10 | 1.19 | 1.03 | 100 |
| MacLeod et al., 1986 [40] | 2 g IV | Bone | Bone, tissue | 13<sup>a</sup> | 3.11 | 0.33 | 46.2 |
|  |  | Synovial fluid | Bone, interstitial | 11 | 1.79 | 0.56 | 81.8 |
| **Pooled** |  |  |  | 86 | 1.62 | 0.75 | 81.4 |
| ***Avibactam*** |  |  |  |  |  |  |  |
| Nicolau et al., 2015 [7] | CAZ-AVI 2000/500 mg q8h | ELF | Lung, interstitial | 4 | 1.19 | 1.03 | 100 |
|  | CAZ-AVI 3000/1000 mg q8h | ELF | Lung, interstitial | 4 | 1.29 | 0.97 | 100 |
| Wölfl-Duchek et al., 2025 [9] | CAZ-AVI 2000/500 mg q8h | CSF | Brain, interstitial unbound | 12 | 1.18 | 1.07 | 100 |
| **Pooled** |  |  |  | 20 | 1.20 | 1.04 | 100 |

AAFE, absolute average fold error; AFE, average fold error; CAZ-AVI, ceftazidime–avibactam; CSF, cerebrospinal fluid; ELF, epithelial lining fluid; IV, intravenous; *n*, number of observed concentrations included in the metrics. <sup>a</sup> Two additional observations reported as zero were excluded.

## 3. Results

### 3.1. Datasets Included in Model Development

The ATM PubMed search identified 253 records (**Figure S1**). The included literature dataset contains 21 ATM studies contributing to systemic or tissue PBPK model development and evaluation. Eight human tissue/body-fluid studies and one rat supportive tissue study [30] were retained for tissue-focused analyses. Plasma or serum concentration–time data from 20 of these studies (34 profiles) were used for systemic model evaluation: 13 studies in healthy volunteers and 7 tissue pharmacokinetic studies in surgical or other patient populations, whose paired serum concentrations were included as described in Section 2.1.

The ATM tissue evidence included blister fluid, CSF, prostate tissue, thoracic and gynecologic surgical tissues, abdominal tissues, bone, synovial fluid, and bronchial secretions. These matrices differed substantially in sampling design and biological interpretation: some provided serial extracellular-fluid profiles, whereas many surgical tissue datasets were cross-sectional and included only one sample per participant. This distinction was retained when assigning evidence strength and interpreting model performance.

The AVI PubMed search identified 324 records (**Figure S2**). Fourteen healthy-volunteer/adult pharmacokinetic studies were included (**Figure S2**), of which ten provided the plasma concentration–time profiles used for systemic model evaluation (**Figure 3**); one of these also included ELF measurements. A dedicated human CSF study was incorporated for CNS evaluation and one rat tissue study [30] was retained as supportive tissue information, yielding 16 studies in the AVI evidence set. The asymmetry between the broad ATM tissue evidence and the more limited AVI tissue evidence was carried forward when classifying tissue predictions as data-supported, supportive, or exploratory.

### 3.2. Aztreonam Systemic PBPK Model Performance

The final ATM model reproduced the major features of the observed plasma concentration–time profiles across the evaluated intravenous doses, infusion durations, and repeated-dose settings. The final systemic structure preserved the known predominantly renal disposition while maintaining a separate contribution from minor nonrenal pathways. The final renal parameters used globally were a GFR fraction of 0.927 and a tubular secretion rate of 5.16 L/h. Both renal parameters were estimated using training profiles only and held fixed during subsequent tissue-specific calibration.

Across 34 plasma/serum profiles from 20 studies (465 concentrations; 13 healthy-volunteer studies and 7 surgical or other patient studies), the ATM model showed an AFE of 0.93, an AAFE of 1.28 and an RMSE of 15.8 mg/L, with 60.4%, 83.7% and 94.0% of predictions within 1.25-, 1.5- and 2-fold of the observed values, respectively (**Figure 2**). Performance was consistent between the training dataset (23 profiles, 274 concentrations; AFE 0.93, AAFE 1.28, 94.9% within 2-fold) and the test dataset (11 profiles, 191 concentrations; AFE 0.92, AAFE 1.28, 92.7% within 2-fold). All predicted AUC and *C*_max_ values were within 2-fold of the observed values; the geometric mean predicted/observed ratio was 0.91 (range 0.58–1.33) for AUC and 1.11 (range 0.68–1.74) for *C*_max_, with 76.5% and 64.7% of ratios within 1.25-fold, respectively. The largest deviations reflected underprediction of the 4–12 h elimination phase in the Scully et al. [31] 1 g and 2 g arms (AAFE 1.82–1.85) and in the serum profile accompanying the Duma et al. [32] CSF study (AAFE 1.88). Performance was comparable between the healthy-volunteer studies (385 concentrations; AAFE 1.28; 93.8% within 2-fold) and the serum data from surgical or other patient populations (80 concentrations; AAFE 1.26; 95.0% within 2-fold), supporting their pooled evaluation. The predicted cumulative urinary recovery of unchanged ATM after a 1 g dose was 71.4% compared with an observed 69.2% (AAFE 1.05 across ten collection times), consistent with predominantly renal elimination.

**Figure 2.**
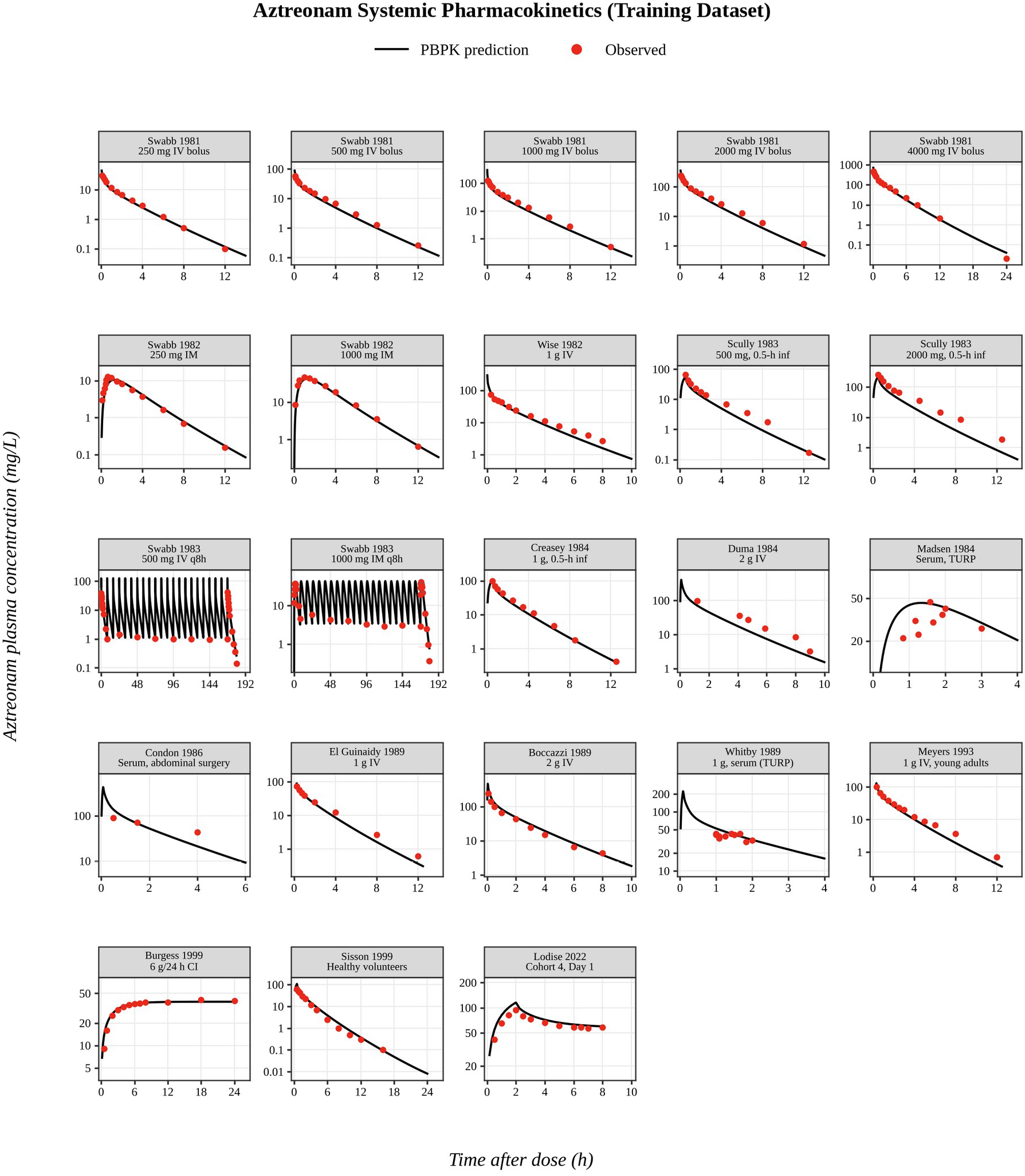
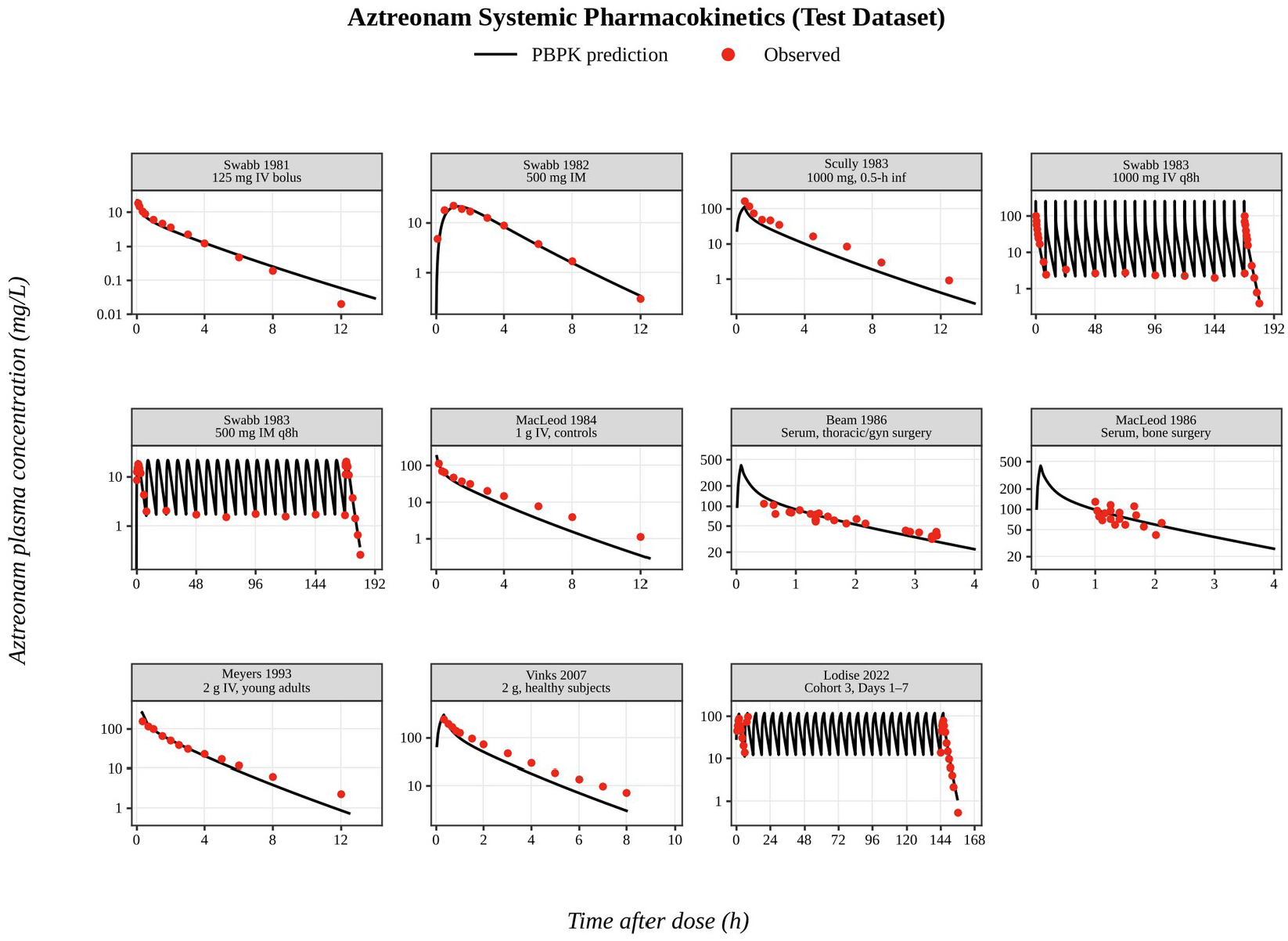
Predicted (black lines) and observed (red circles) aztreonam plasma concentration–time profiles in the (upper) training and (lower) test datasets. Each panel represents one study arm; concentrations are shown on a semi-logarithmic scale. Data sources: [15,16,31–48].

### 3.3. Avibactam Systemic PBPK Model Performance

The final AVI model similarly reproduced the principal systemic concentration–time behavior represented in the healthy-adult development database. The model retained high plasma unbound fraction and predominantly renal elimination, with glomerular filtration supplemented by a fitted tubular secretory process (final estimate 9.42 L/h). Systemic elimination parameters were fixed before ELF- and CSF-specific refinement. Data obtained with different beta-lactam partners were used only when the AVI dose and concentration measurements were independently interpretable.

Across 45 plasma profiles from 10 studies (533 concentrations), the AVI model showed an AFE of 1.05, an AAFE of 1.23 and an RMSE of 2.85 mg/L, with 66.6%, 90.2% and 97.2% of predictions within 1.25-, 1.5- and 2-fold of the observed values, respectively (**Figure 3**). Results were similar for the training dataset (30 profiles, 357 concentrations; AFE 1.02, AAFE 1.23, 97.2% within 2-fold) and the test dataset (15 profiles, 176 concentrations; AFE 1.11, AAFE 1.22, 97.2% within 2-fold). All predicted AUC and *C*_max_ values were within 2-fold of the observed values, with geometric mean predicted/observed ratios of 1.07 (range 0.83–1.46) for AUC and 1.02 (range 0.74–1.58) for *C*_max_; 88.9% of AUC ratios and 80.0% of *C*_max_ ratios were within 1.25-fold. The largest deviations occurred in the Day 7 profiles of Lodise et al. [48] (AAFE 1.50–1.57), where terminal-phase concentrations were modestly overpredicted.

**Figure 3.**
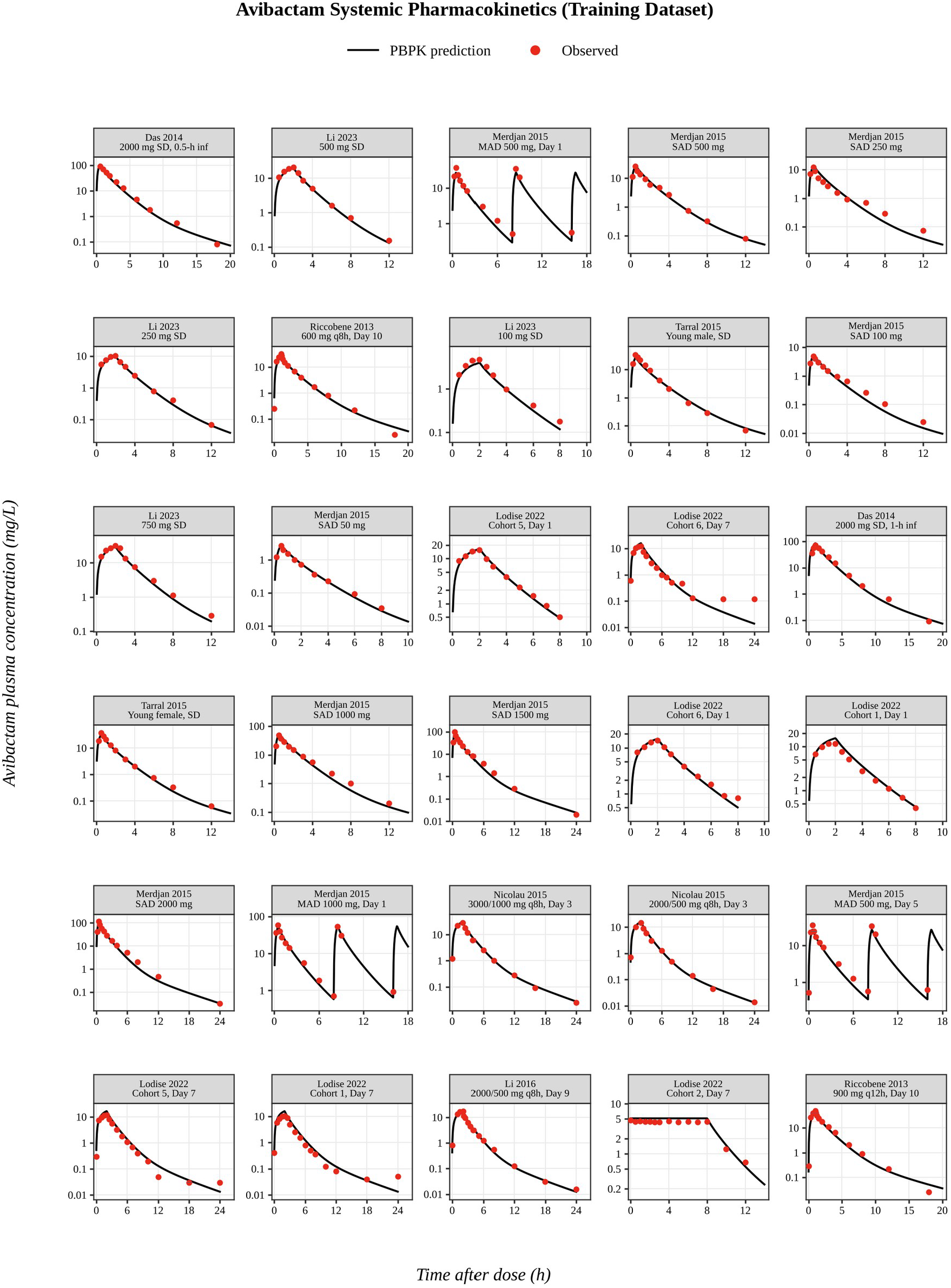
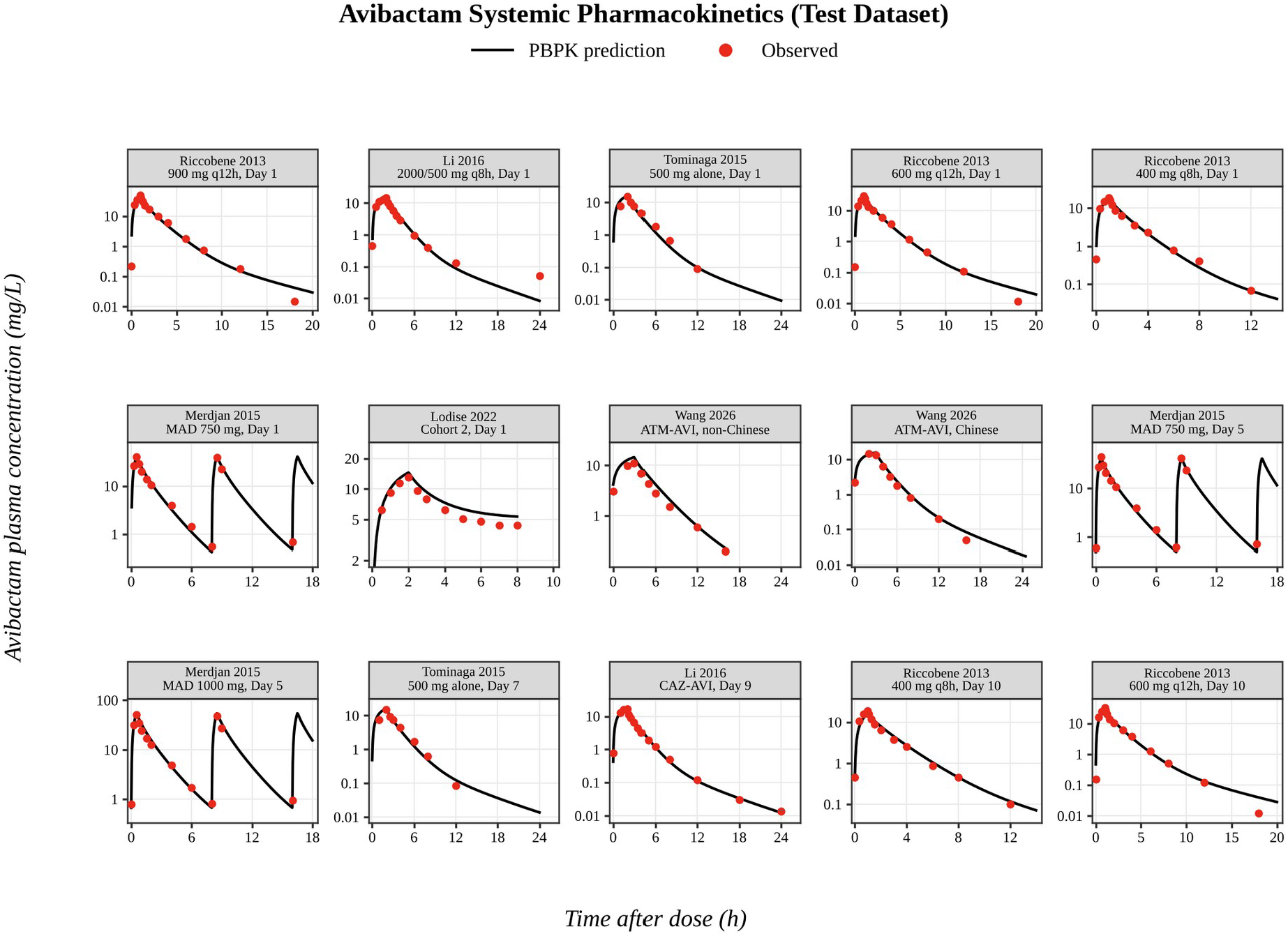
Predicted (black lines) and observed (red circles) avibactam plasma concentration–time profiles in the (upper) training and (lower) test datasets. Each panel represents one study arm; concentrations are shown on a semi-logarithmic scale. Data sources: Riccobene et al. [49], Das et al. [50], Merdjan et al. [51], Tarral and Merdjan [52], Nicolau et al. [7], Tominaga et al. [53], Li et al. (2016) [54], Lodise et al. [48], Li et al. (2023) [55] and Wang et al. [56].

### 3.4. Human Tissue Pharmacokinetic Profiles and Final Tissue Parameters

Predicted ATM concentrations were compared with 86 observations from 16 tissue or biological-fluid datasets in eight human studies (**Figure 4**; **Table 3**). Across all matrices, the AAFE was 1.62 and the AFE was 0.75, and 81.4% and 60.5% of predictions were within 2- and 1.5-fold of the observed values, respectively. Thoracic and gynecologic surgical tissues from Beam et al. [39] were well described, with AAFE values of 1.15 for skeletal muscle, 1.44 for sternum, 1.51 for ovary and 1.29 for myometrium, and all observations within 2-fold.

**Figure 4.**
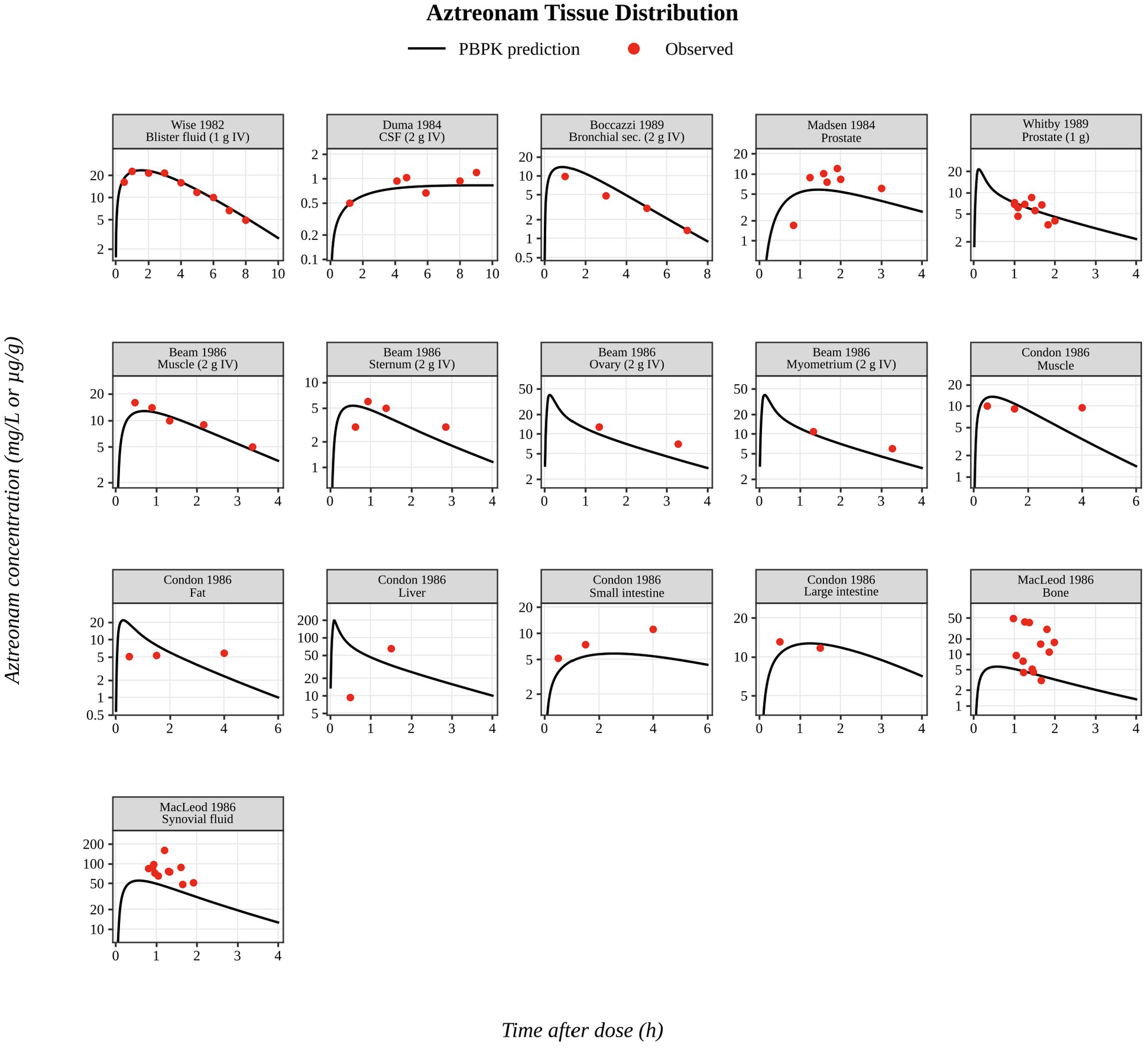
Predicted (black lines) and observed (red circles) aztreonam concentrations in human tissues and biological fluids. Panel titles give the study and observed matrix; the corresponding PK-Sim outputs are listed in **Table 3**. Tissue concentrations are expressed in µg/g (assumed equal to mg/L) and fluid concentrations in mg/L.

All human tissue and body-fluid observations were used to inform tissue-specific parameters, and none was withheld. The tissue metrics in this section therefore describe calibration performance rather than independent validation; only the systemic models were evaluated against test data.

The ATM tissue datasets showed matrix-specific distribution behavior and required different levels of local model refinement. In the Wise et al. [33] blister-fluid dataset, skin interstitial exposure reproduced the delayed extracellular-fluid peak and served as a relatively strong anchor for peripheral interstitial distribution (AAFE 1.06; all nine observations within 1.25-fold); the final skin parameters were an interstitial/plasma partition coefficient of 0.90, intracellular/plasma partition coefficient of 0.08, and endothelial permeability of 1.00 × 10−4 cm/min. For the Duma CSF dataset, noninflamed CSF observations were used to characterize baseline CNS behavior, yielding a brain interstitial/plasma partition coefficient of 0.08, intracellular/plasma partition coefficient of 0.02, and endothelial permeability of 2.06 × 10−9 cm/min. Predicted unbound brain interstitial concentrations reproduced the low and delayed CSF exposure (AAFE 1.22; all observations within 2-fold). Inflamed-meninges observations were not assumed to represent the healthy baseline BBB state.

Prostate tissue observations from Madsen et al. [36] and Whitby et al. [43] were represented using the gonads compartment as a surrogate, with a final gonads interstitial/plasma partition coefficient of 1.80. The final model reproduced the approximate magnitude and decline of the observed prostate concentrations while maintaining the associated serum profile. Agreement was closer for the Whitby dataset (AAFE 1.19; all observations within 2-fold) than for the Madsen dataset (AAFE 1.77; AFE 0.76), in which most observations between 1.25 and 3 h were underpredicted by approximately 1.5-fold. Bone data from MacLeod et al. [40] were represented with a bone interstitial/plasma partition coefficient of 0.40 and intracellular/plasma partition coefficient of 0.03. The model captured the general magnitude and temporal decline of bone exposure but tended to underpredict some high individual observations; the observed bone concentrations varied more than 10-fold (3.1–49 µg/g) within 1–2 h after dosing, resulting in an AAFE of 3.11 and an AFE of 0.33; synovial-fluid concentrations were of a similar order to predicted bone interstitial exposure but were underpredicted by approximately 1.8-fold on average (AFE 0.56; 81.8% within 2-fold) and were treated as supportive rather than anatomically identical measurements.

Abdominal surgical tissue data [38] provided cross-sectional support for muscle, intestinal, skin, fat, and liver distribution. Final interstitial/plasma partition coefficients were 0.70 for muscle, 1.00 for small intestine, 0.64 for fat and 2.00 for liver; the large-intestine coefficient was calculated by PK-Sim. Agreement was more consistent for muscle and intestinal observations than for the sparse fat and liver data, which showed greater residual variability and were interpreted as supportive (AAFE 1.61 for muscle, 1.61 and 1.16 for small and large intestine, 2.40 for fat and 3.90 for liver). For fat and liver, the model overpredicted the 0.5 h observations and underpredicted the later observations, with only two to three observations available per tissue. The fat interstitial/plasma partition coefficient of 0.64 and endothelial permeability of 4.87 × 10−3 cm/min were retained from the final parameter-identification solution.

Bronchial-secretion data [42] were compared cautiously with lung interstitial exposure. The final lung parameters were an interstitial/plasma partition coefficient of 0.15, intracellular/plasma partition coefficient of 0.22, and endothelial permeability of 1.89 × 10−6 cm/min. The model reproduced the overall temporal decline in airway secretion exposure with modest overprediction at 1 and 3 h (1.4- and 1.5-fold) and close agreement at 5 and 7 h (AAFE 1.22; all observations within 2-fold). Because bronchial secretions represent airway-lumen mucus rather than true interstitial fluid, this comparison was retained as a physiologic surrogate rather than a direct compartment identity.

For AVI, tissue-specific refinement was deliberately more limited because direct human tissue information was concentrated in pulmonary and CNS matrices. Most tissues retained the mechanistic interstitial/plasma partition coefficient of approximately 0.92. The pulmonary value was set to 0.40 to align the model with the reported human ELF penetration, whereas the brain interstitial/plasma partition coefficient was set to 0.05 to reflect limited human CSF penetration. The final fitted brain endothelial permeability was 2.5 × 10−9 cm/min. Predictions in tissues lacking direct AVI observations were therefore treated as whole-body model extrapolations rather than equally validated tissue estimates.

Using these settings, the AVI model reproduced all 20 tissue observations within 1.5-fold (**Figure 5**; **Table 3**). ELF concentrations after ceftazidime–avibactam 2000/500 mg and 3000/1000 mg every 8 h were predicted with AAFE values of 1.19 and 1.29, respectively, and CSF concentrations from Wölfl-Duchek et al. [9] with an AAFE of 1.18 (pooled AAFE 1.20; AFE 1.04).

**Figure 5.**
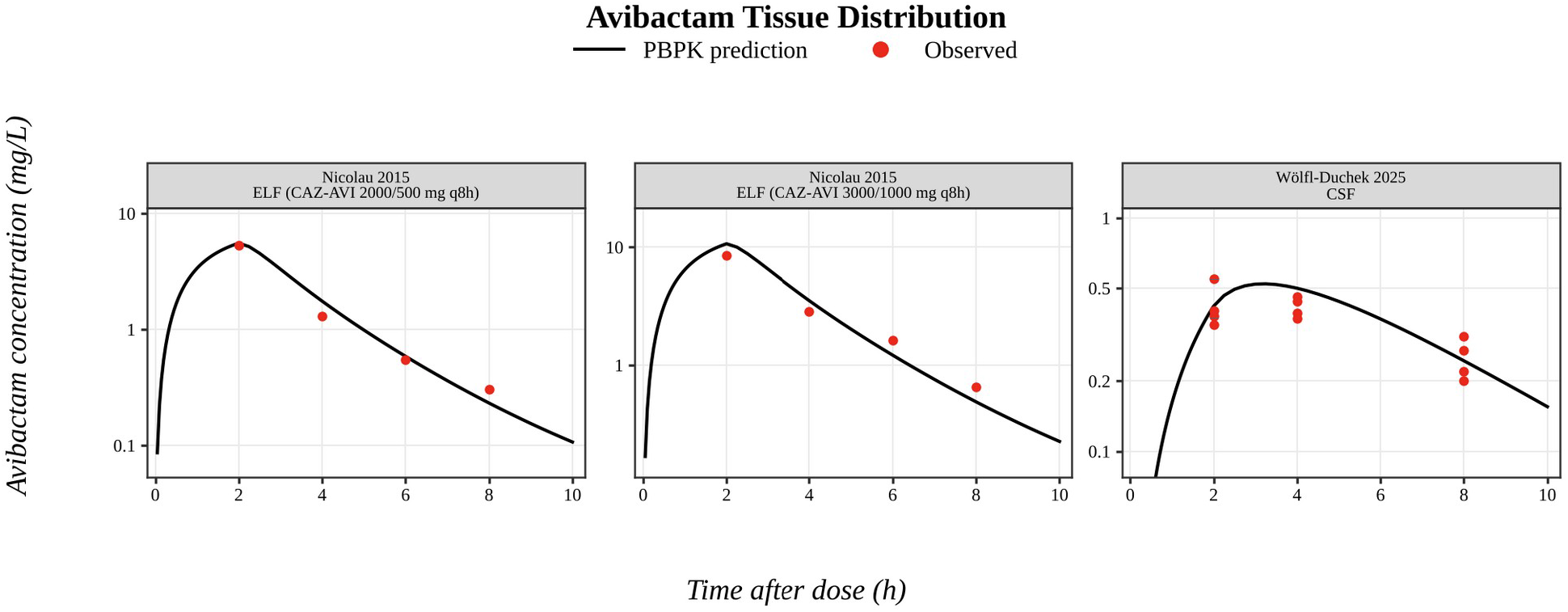
Predicted (black lines) and observed (red circles) avibactam concentrations in epithelial lining fluid (ELF) and cerebrospinal fluid (CSF). CAZ-AVI, ceftazidime–avibactam.

### 3.5. Sensitivity Analysis

For ATM plasma after a 4 g IV dose, AUC_inf_ was most sensitive to the plasma fraction unbound (*S* = −0.97) and kidney volume (*S* = −0.74), which scales glomerular filtration in PK-Sim (**Figure 6A**). Renal process parameters had moderate effects (GFR fraction −0.38; tubular secretion −0.29), whereas the nonrenal terms had smaller effects (liver volume −0.29; biliary plasma clearance −0.18; hepatic plasma clearance −0.12), consistent with predominantly renal elimination and the approximately 70% urinary recovery of unchanged drug. No parameter reached |*S*| ≥ 0.5 for plasma *C*_max_; the largest coefficient was for hematocrit (0.40).

**Figure 6.**
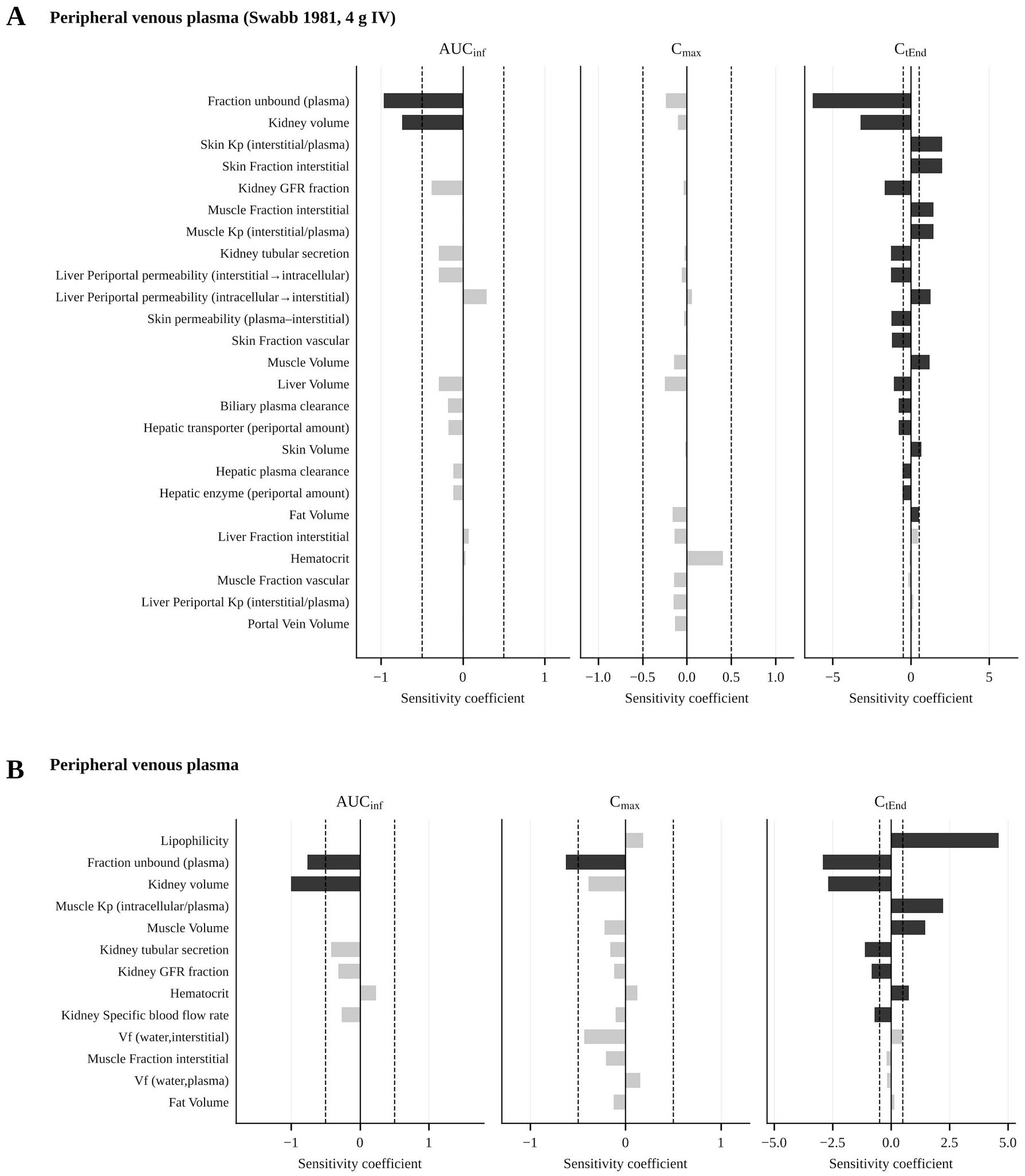
Local sensitivity analysis of plasma exposure for (A) aztreonam (Swabb et al. [15], 4 g IV bolus) and (B) avibactam. Bars show sensitivity coefficients for AUC_inf_, *C*_max_ and *C*_tEnd_; dark bars, |*S*| ≥ 0.5; grey bars, 0.1 ≤ |*S*| < 0.5; dashed lines, ±0.5. Parameters with |*S*| ≥ 0.1 for AUC_inf_ or *C*_max_, or |*S*| ≥ 0.5 for *C*_tEnd_, are shown. Tissue and biological-fluid outputs are shown in **Figures S3** (aztreonam) and **S4** (avibactam).

Across the ATM tissue and biological-fluid outputs, AUC was governed by the same systemic determinants, fraction unbound (−0.58 to −1.25) and kidney volume (−0.65 to −0.84), together with the interstitial/plasma partition coefficient of the mapped tissue, which showed an approximately proportional effect (*S* ≈ 0.97–1.00 for skin, lung, muscle, fat, bone and gonads; 0.66 for small intestine and 0.76 for liver) (**Figure S3**). Tissue endothelial permeability and vascular fraction affected *C*_max_ (e.g., *S* = 0.56 for skin and 0.52 for lung permeability) but not AUC (|*S*| ≤ 0.01), indicating that these terms shaped the early distribution phase rather than overall tissue exposure. The CSF output behaved differently: AUC_tEnd_ and *C*_max_ were highly sensitive to log P (*S* = −6.54 and −6.76; because the reference value was negative, a higher lipophilicity increased CSF exposure) and were positively related to fraction unbound (*S* = 1.08), consistent with unbound drug permeating the blood–brain barrier. Liver tissue exposure depended on several liver structural parameters (interstitial fraction 0.79; interstitial/plasma partition coefficient 0.76), and large-intestine exposure depended on the organism-level interstitial water fraction (0.58).

For AVI plasma, AUC_inf_ was most sensitive to kidney volume (*S* = −1.00) and fraction unbound (−0.76), followed by tubular secretion (−0.42) and GFR fraction (−0.31), and fraction unbound was the only parameter with |*S*| ≥ 0.5 for *C*_max_ (−0.62) (**Figure 6B**). The ELF output (lung interstitial) was proportional to the lung interstitial/plasma partition coefficient (*S* = 1.00 for AUC_inf_ and *C*_max_) and otherwise followed the systemic determinants. The CSF output was most sensitive to log P (|*S*| = 3.64 for AUC_inf_ and 1.48 for *C*_max_), brain endothelial permeability (0.90 and 0.96) and kidney volume (−1.00 and −0.68), and *C*_max_ was also sensitive to fraction unbound (0.95) and the brain interstitial/plasma partition coefficient (−0.62) (**Figure S4**).

Overall, the parameters with |*S*| ≥ 0.5 for AUC or *C*_max_ primarily included fraction unbound, renal filtration capacity, tissue-specific partition coefficients, endothelial permeability, tissue structural parameters and, for CNS outputs, log P. These comprise physiological system parameters, literature-informed inputs and parameters estimated from human plasma or tissue observations. Sensitivity coefficients of all parameters shown in **Figure 6** and **Figures S3 and S4** are listed in Supplementary **Table S3**.

## 4. Discussion

In this study, whole-body PBPK models of ATM and AVI were developed from published human data, evaluated against systemic data and calibrated to human tissue and body-fluid data where available. Three main findings emerged. First, 94.0% of ATM and 97.2% of AVI systemic concentrations were within 2-fold of observations, with AAFE values of 1.28 and 1.23, respectively; all evaluated AUC and Cmax ratios were within 2-fold, and performance was similar across the training and test profiles. Second, after tissue-informed calibration, 81.4% of ATM tissue and body-fluid observations and all AVI ELF and CSF observations were within 2-fold of the predictions. Agreement differed between matrices, and because all tissue data were used for calibration, it reflects calibration rather than independent validation. Third, local sensitivity analysis identified fraction unbound, renal filtration capacity, tissue-specific partition coefficients, endothelial permeability and tissue structural parameters as influential, with log P particularly important for the CNS surrogate outputs. These sensitivities characterize the behavior of the specified models and do not independently establish the underlying physiological mechanisms.

Prior to this study, few mechanistic models had described the tissue distribution of either component. For ATM, Hsueh et al. used PBPK modeling to predict the effect of reduced kidney function on the systemic exposure of drugs eliminated by renal organic anion transporters [10], but tissue concentrations were not addressed. Ye et al. developed a multi-species ATM PBPK model in GastroPlus, in which a rat model optimized against plasma data was extrapolated to other species, including humans, by allometric scaling, with tissue-to-plasma partition coefficients predicted *in silico* [11]. That model predicted high partitioning into the kidney, but its human tissue predictions were not compared with human tissue or body-fluid observations. For AVI, ELF exposure has been described by a population model with a single ELF compartment linked to plasma, developed from bronchoalveolar lavage data in healthy volunteers [8], and Vallée et al. developed a minimal PBPK model of ceftazidime–avibactam from renal microdialysis in rats and pigs [12]. Each of these models addresses a single drug, a single site or non-human data.

The models presented in this study differ from earlier work in three aspects. First, both components were developed within the same whole-body PBPK framework, enabling subsequent simulations of their simultaneous exposures at individual infection sites. Second, tissue distribution was calibrated to human data from several matrices (blister fluid, bronchial secretions, CSF, ELF, prostate and surgical tissue) instead of relying only on *in silico* partition coefficients or animal data. Third, the models distinguish total tissue concentrations from unbound interstitial concentrations, allowing calibration against the measured matrices and subsequent prediction of extracellular exposure. For drugs with limited intracellular penetration, tissue-homogenate concentrations may underestimate extracellular concentrations and should not be interpreted as direct measurements of unbound interstitial exposure. The tissue predictions are nevertheless not equally supported. For ATM, the serial blister-fluid profile was the strongest anchor for peripheral interstitial distribution (AAFE 1.06), whereas bone, liver and fat were represented by few cross-sectional surgical samples with wide scatter, and predictions for these tissues should be regarded as supportive rather than validated. For AVI, direct human site data were limited to ELF and CSF, both obtained with ceftazidime–avibactam [7,9], and predictions for all other tissues are whole-body extrapolations from the mechanistic partition coefficients.

The approved ATM-AVI regimen was selected from plasma PTA analyses in patients with complicated intra-abdominal infection [4]. In the descriptive phase 3 REVISIT study, clinical cure at the test-of-cure visit was similar for ATM-AVI and meropenem in complicated intra-abdominal infection (76.4% vs 74.0%) but lower in both arms in HAP/VAP (45.9% vs 41.7%) [5]. These outcomes cannot be attributed to drug exposure: the study was not powered for comparisons between infection types, the HAP/VAP subgroup was small, and pneumonia populations generally differ from intra-abdominal populations in severity of illness and source control. The lung is an important site of uncertainty for ATM exposure. Penetration of IV ATM into ELF has not been measured in humans [3], and the pulmonary prediction relies on bronchial secretions as a surrogate. AVI ELF exposure is better characterized [7,8], but neither ELF nor bronchial secretions are anatomically equivalent to lung interstitial fluid. Agreement with these observations informs pulmonary exposure estimates without independently validating lung interstitial or joint exposure. Whether unbound ATM concentrations in the lung are sufficient for HAP/VAP, particularly in critically ill patients with augmented renal clearance or isolates with elevated MICs, therefore cannot be answered from plasma-based PTA alone and is a question that the site-specific models described here are designed to address.

This analysis, however, has several limitations. First, the models describe adults with normal renal function; renal impairment, augmented renal clearance, renal replacement therapy and paediatric populations were not evaluated. Second, most observations were digitized from published figures or obtained from group-level summaries. Tissue concentrations reported per gram were converted to per-milliliter values assuming a tissue density of 1 g/mL. Third, several matrices were mapped to surrogate model outputs (prostate and myometrium to the gonads compartment, synovial fluid to bone interstitial fluid, ELF and bronchial secretions to lung interstitial fluid, and CSF to unbound brain interstitial fluid), and surgical tissue homogenates were mostly cross-sectional, with one sample per participant. Fourth, plasma profiles were allocated randomly by profile, so profiles from the same study could appear in both datasets, and ATM log P was estimated before the split. Although fitted renal elimination parameters were estimated using training profiles only, the test datasets therefore provide internal rather than independent external evaluation; the ATM test profiles were not fully independent of earlier model development. In addition, all human tissue observations were used to calibrate tissue parameters and none was withheld, so tissue agreement reflects calibration rather than independent validation. Fixing elimination parameters during tissue calibration does not guarantee unchanged systemic concentration profiles, because distribution parameters may affect systemic PK. The fitted renal parameters should be interpreted as effective model inputs: agreement with systemic PK and available renal disposition data does not uniquely identify the individual contributions of filtration and secretion. Fifth, AVI concentrations were obtained with different β-lactam partners, and the ATM and AVI models were developed independently, without explicitly modeling potential pharmacokinetic interactions between the components. Finally, compound parameters were fixed, including the ATM fraction unbound (0.44, compared with approximately 0.62 in the ATM-AVI product information); only a local sensitivity analysis was performed, and the joint uncertainty of the fitted parameters was not propagated. In addition, neither model was evaluated against human kidney tissue; a minimal PBPK model based on renal microdialysis in rats and pigs predicted renal interstitial concentrations of ceftazidime and AVI several-fold higher than unbound plasma [12], but the direction and magnitude of prediction error in human renal interstitial exposure remain uncertain. The CNS predictions were calibrated to CSF from subjects with non-inflamed meninges and do not represent the increase in barrier permeability that accompanies meningeal inflammation, which raised ATM CSF concentrations approximately fourfold in patients with meningitis [32]; the CSF surrogate outputs were also highly sensitive to log P, which was estimated from an in silico starting value for ATM and predicted for AVI. Agreement with observed CSF concentrations does not establish the accuracy of brain interstitial exposure because the blood–brain and blood–CSF barriers and fluid turnover differ. The fitted brain permeability should therefore be interpreted as an effective parameter for the surrogate mapping.

Nevertheless, the models developed here provide the basis for a companion analysis (manuscript in preparation), in which the predicted unbound interstitial concentrations of both components are used to estimate site-specific joint probability of target attainment for ATM-AVI and to examine whether the approved regimen attains the joint targets at each infection site, with particular attention to the lung. Beyond that analysis, the framework will be extended to the populations in which ATM-AVI is most often used and dosing is least certain, including critically ill patients with augmented renal clearance, patients with renal impairment or receiving continuous renal replacement therapy, and neonates. Prospective ELF sampling of ATM after IV administration would provide a direct clinical basis for assessing the ELF-related surrogate predictions, and tissue data withheld from calibration would allow independent validation of the tissue predictions.

## 5. Conclusions

Whole-body PBPK models of ATM and AVI were developed and evaluated against human systemic data and calibrated to human tissue data. Most plasma concentrations were predicted within 2-fold (94.0% for ATM and 97.2% for AVI), and after calibration the ATM and AVI models reproduced most of the available human tissue and body-fluid observations within 2-fold. The models provide a basis for predicting unbound interstitial exposure of ATM and AVI at the sites where infections are treated. Calibration agreement was strongest for ATM blister fluid, CSF under non-inflamed conditions and AVI ELF and CSF. These observations support the respective surrogate outputs but do not independently validate interstitial exposure; predictions for tissues with few or no human data, including ATM ELF, remain supportive or exploratory. To our knowledge, these are the first whole-body PBPK models of ATM and AVI informed by human tissue data. Because drug concentrations at most infection sites cannot be measured routinely in patients, such models offer a practical framework for exploring whether dosing regimens may achieve adequate exposure at infection sites, and to identify the sites at which targeted clinical sampling would be most informative.

## Supplementary Materials

The following supporting information is available with this preprint: **Figure S1**: PRISMA flow diagram for aztreonam pharmacokinetic and tissue concentration study selection; **Figure S2**: PRISMA flow diagram for avibactam pharmacokinetic and tissue concentration study selection; **Figure S3**: Local sensitivity analysis of aztreonam tissue and biological-fluid outputs; **Figure S4**: Local sensitivity analysis of avibactam ELF and CSF outputs; **Table S1**: Tissue-specific parameters of the final aztreonam PBPK model; **Table S2**: Tissue-specific parameters of the final avibactam PBPK model; **Table S3**: Local sensitivity coefficients of the aztreonam and avibactam PBPK models.

## Author Contributions

Conceptualization, L.H., Y.L., J.F.K., S.K., J.T., R.Z., S.J.D. and B.T.T.; methodology, L.H.; software, L.H.; validation, L.H.; formal analysis, L.H.; investigation, L.H.; data curation, L.H.; writing—original draft preparation, L.H.; writing—review and editing, L.H., Y.L., J.F.K., S.K., J.T., R.Z., S.J.D. and B.T.T.; visualization, L.H.; supervision, B.T.T.; project administration, B.T.T.; funding acquisition, B.T.T. All authors have read and agreed to the posted version of the manuscript.

## Funding

The research presented in this report was supported by the National Institute of Allergy and Infectious Diseases of the National Institutes of Health under award numbers R01AI148560 and R01AI165997.

## Institutional Review Board Statement

Not applicable. This study used aggregate pharmacokinetic data from previously published studies.

## Informed Consent Statement

Not applicable.

## Data Availability Statement

All pharmacokinetic data used in this study were obtained from previously published studies cited in the article. Model input parameters are reported in the article and Supplementary Materials. The PBPK model files and analysis scripts are available from the corresponding author upon reasonable request.

## Conflicts of Interest

The authors declare no conflicts of interest. The funders had no role in the design of the study; in the collection, analyses, or interpretation of data; in the writing of the manuscript; or in the decision to publish the results.

## Notes

### Competing Interest Statement

The authors have declared no competing interest.

