## Supplementary Materials for "Human Tissue-Informed Physiologically Based Pharmacokinetic Models of Aztreonam and Avibactam: Development and Evaluation Against Systemic and Tissue Data"

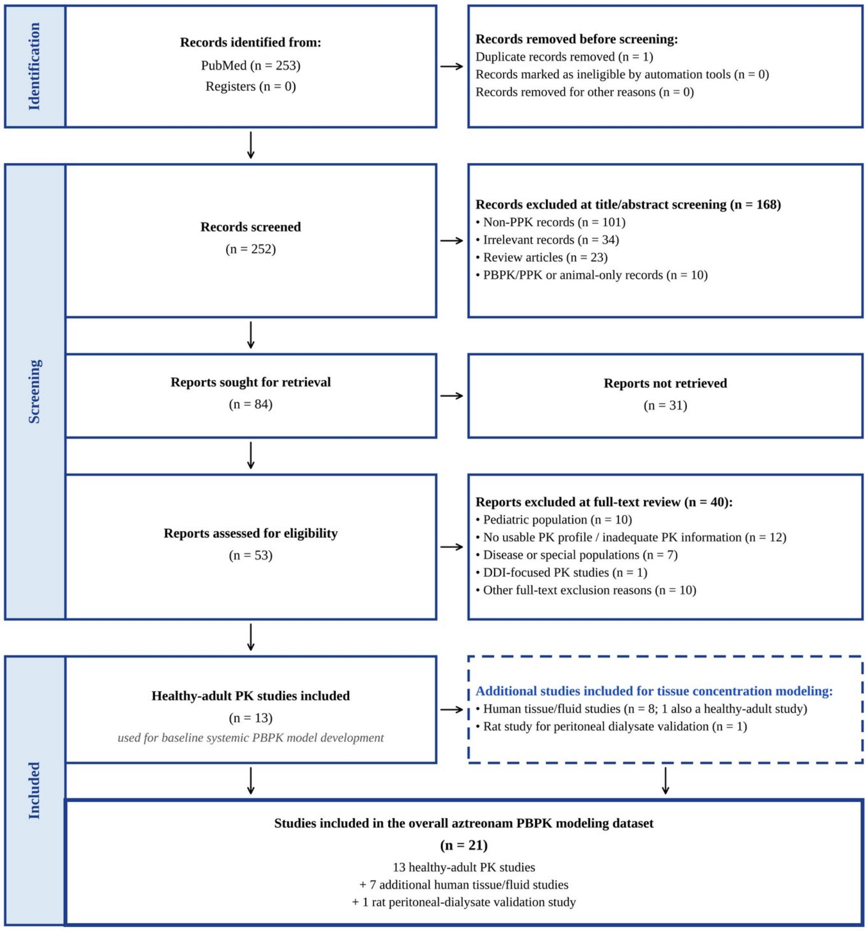


**Figure S1.** PRISMA flow diagram for aztreonam pharmacokinetic and tissue concentration study selection.

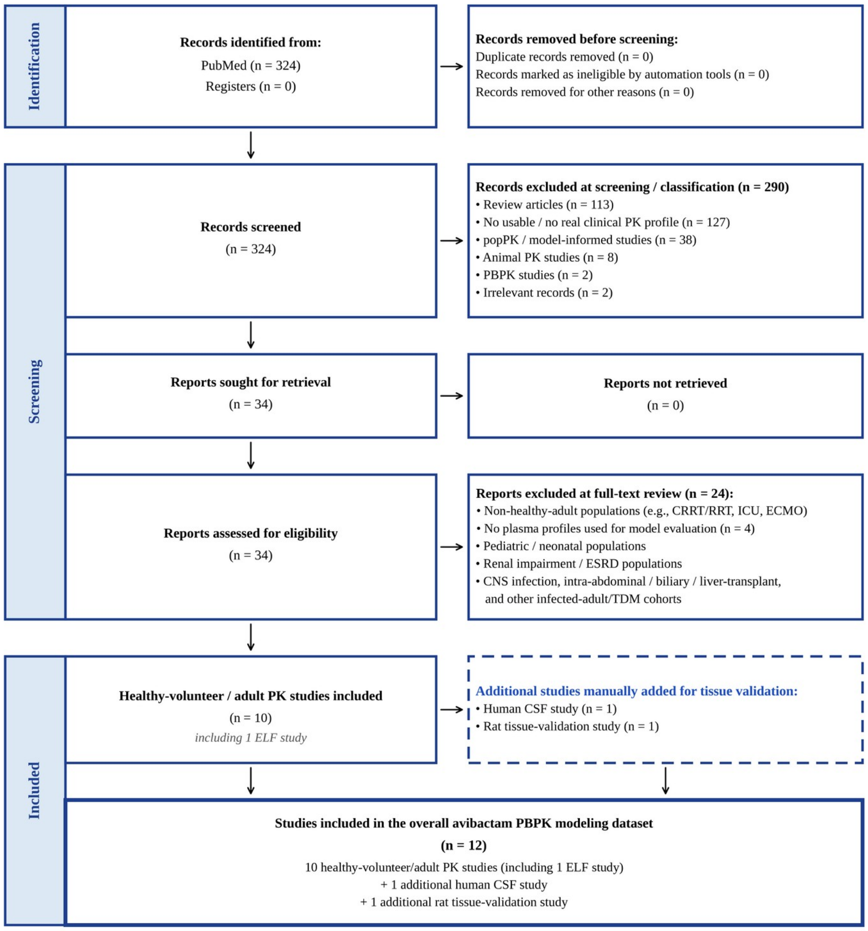



**Figure S2.** PRISMA flow diagram for avibactam pharmacokinetic and tissue concentration study selection.

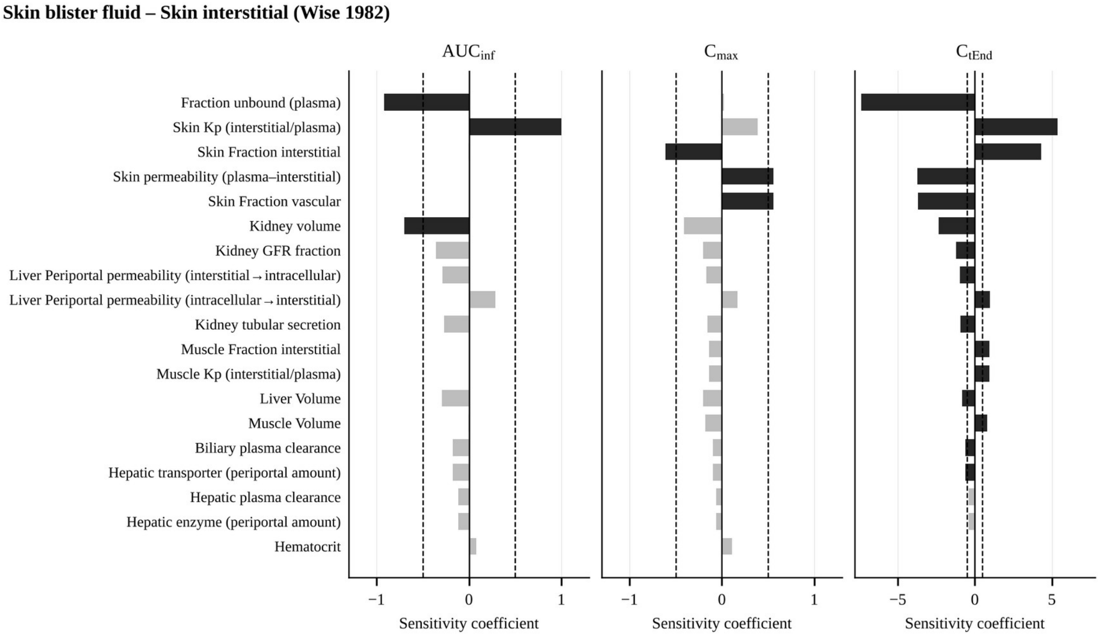

**CSF – Brain interstitial, unbound (Duma 1984)**

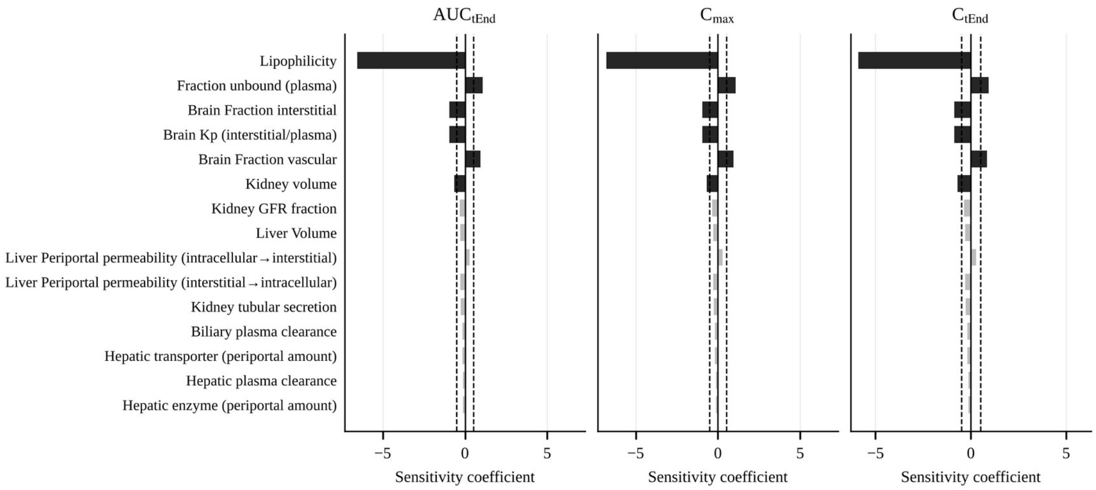


**Bronchial secretion – Lung interstitial (Boccazzi 1989)**

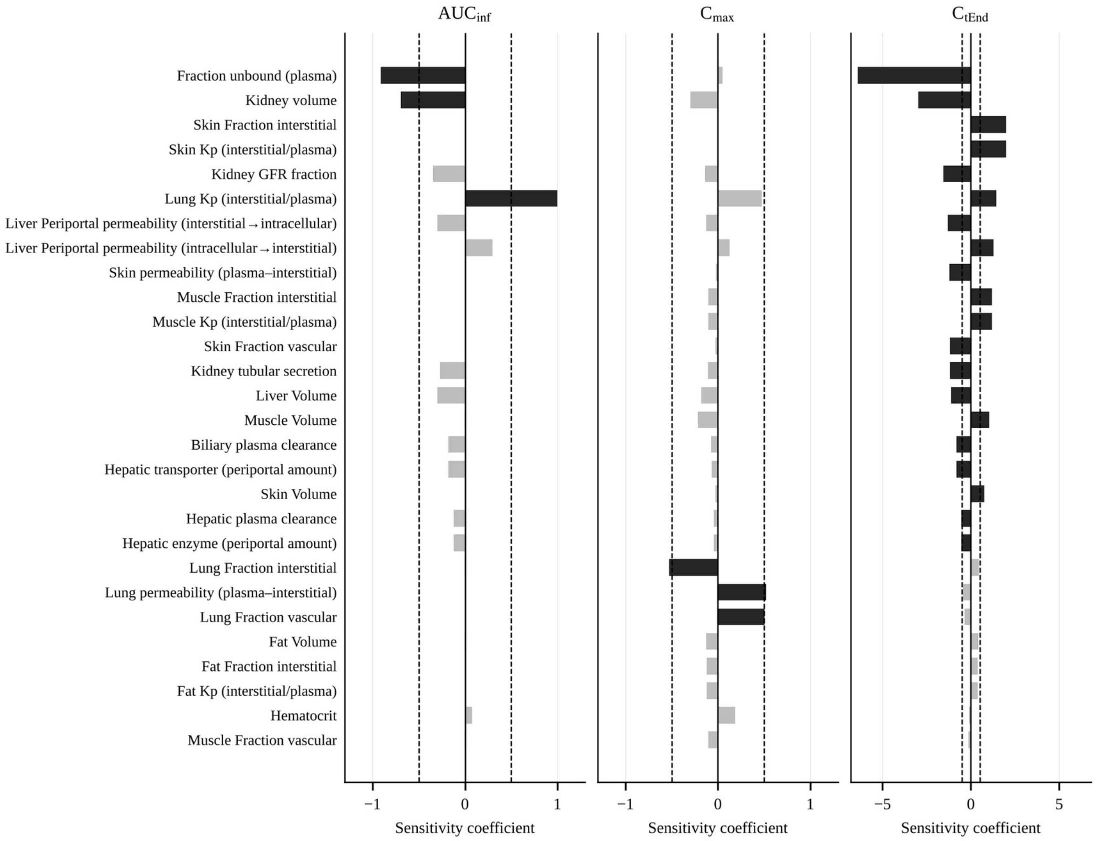

**Prostate – Gonads tissue (Madsen 1984)**

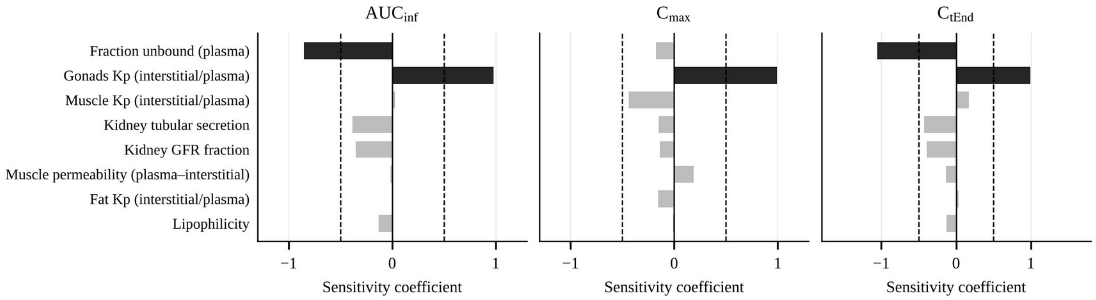


**Prostate – Gonads tissue (Whitby 1989)**

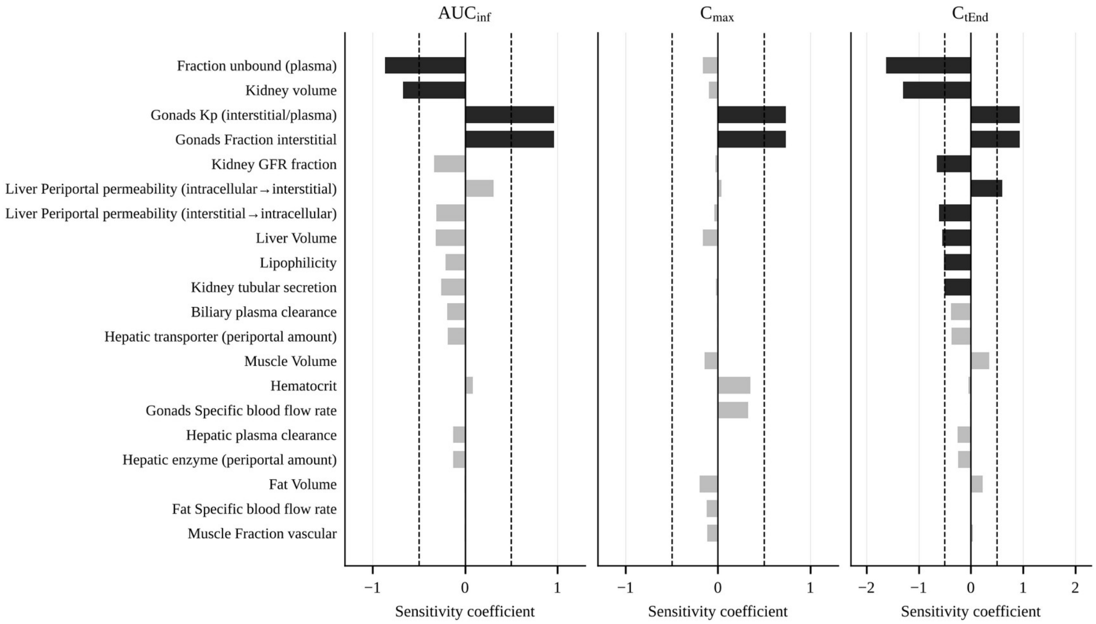

**Skeletal muscle – Muscle tissue (Beam 1986)**

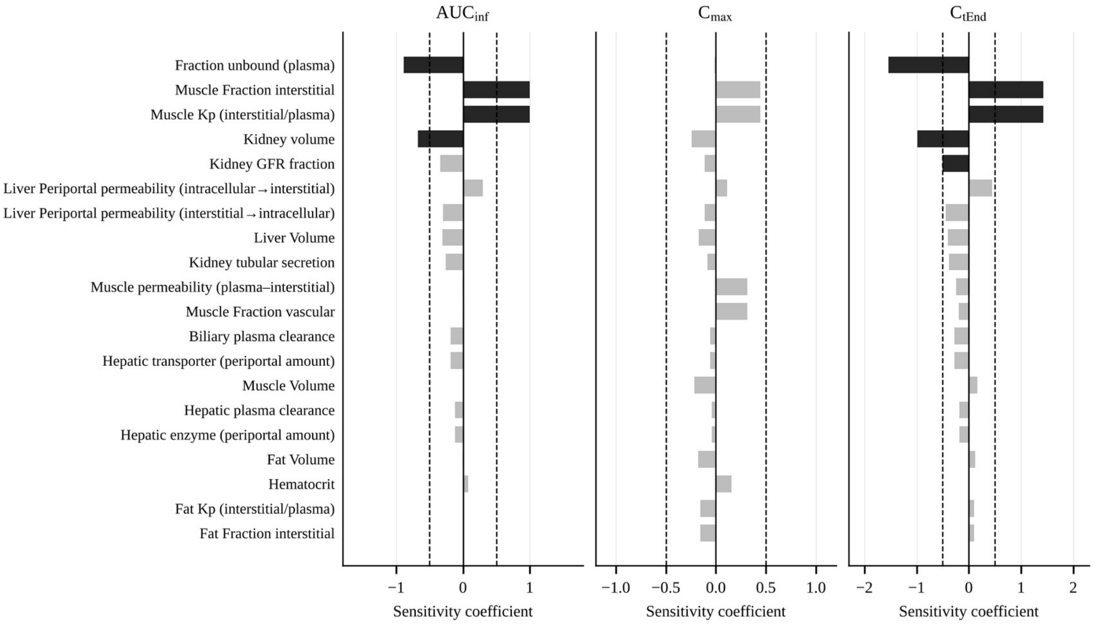


**Sternum – Bone tissue (Beam 1986)**

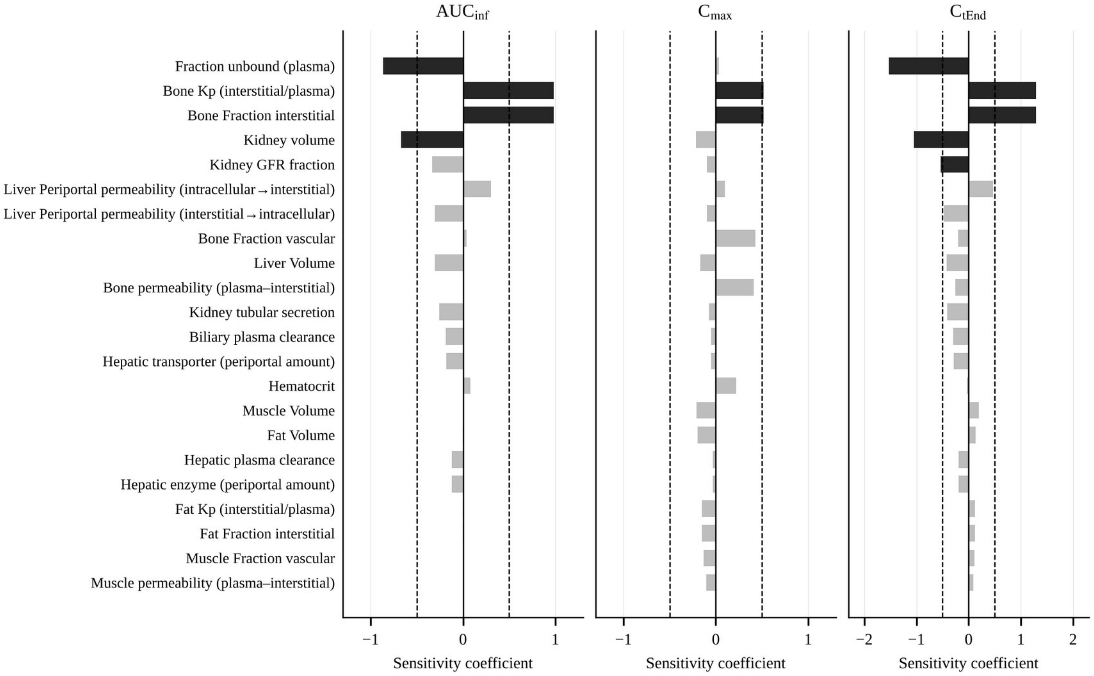

**Ovary / myometrium – Gonads tissue (Beam 1986)**

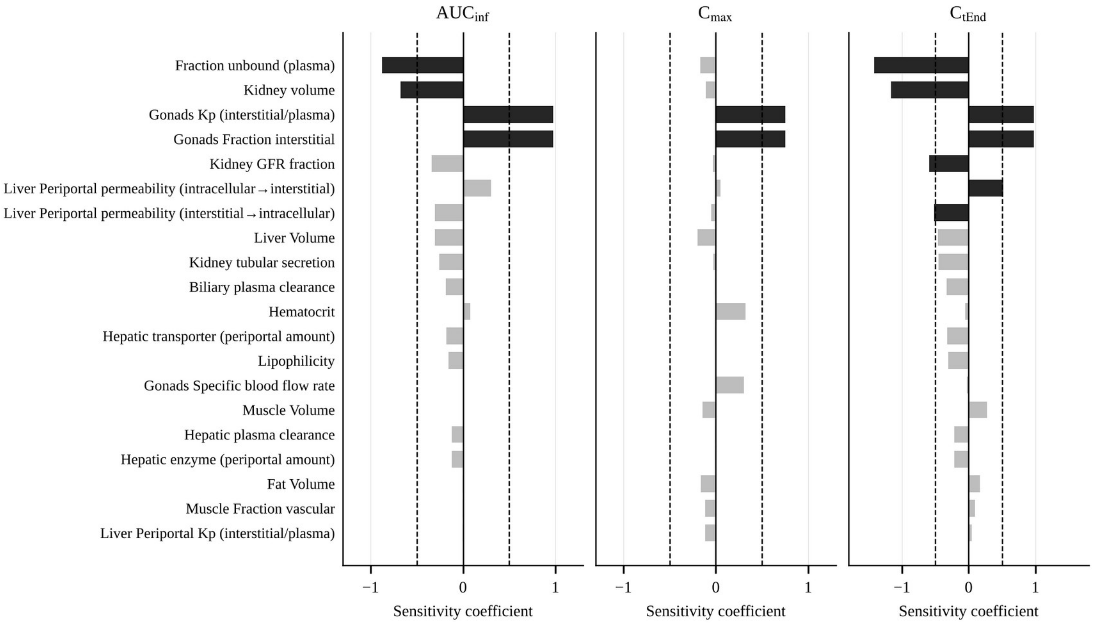



**Skeletal muscle – Muscle tissue (Condon 1986)**

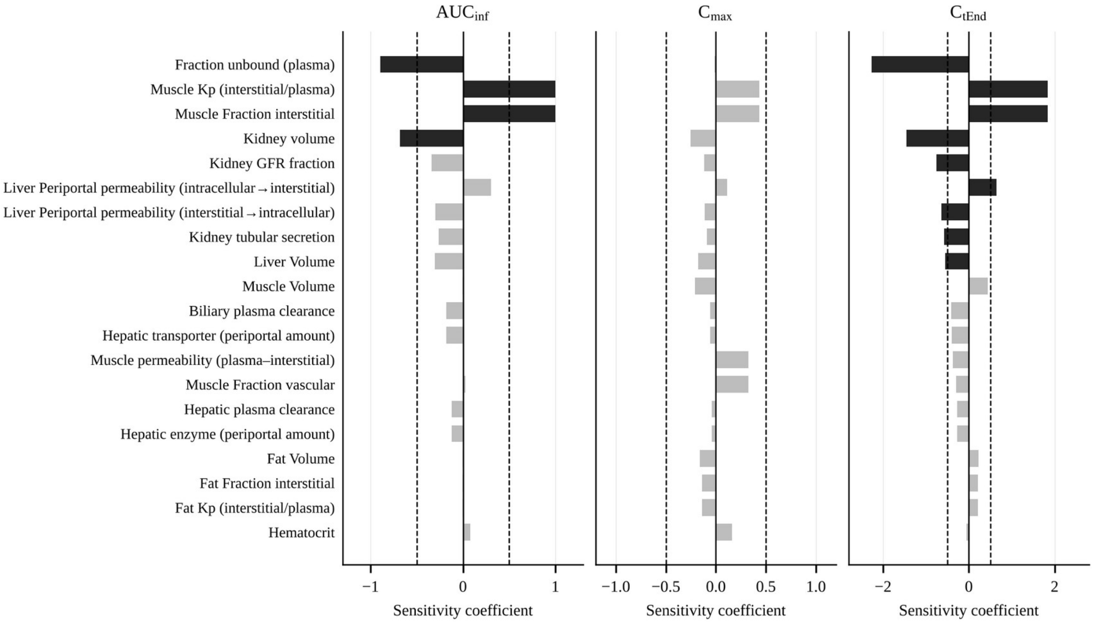

**Fat – Fat tissue (Condon 1986)**

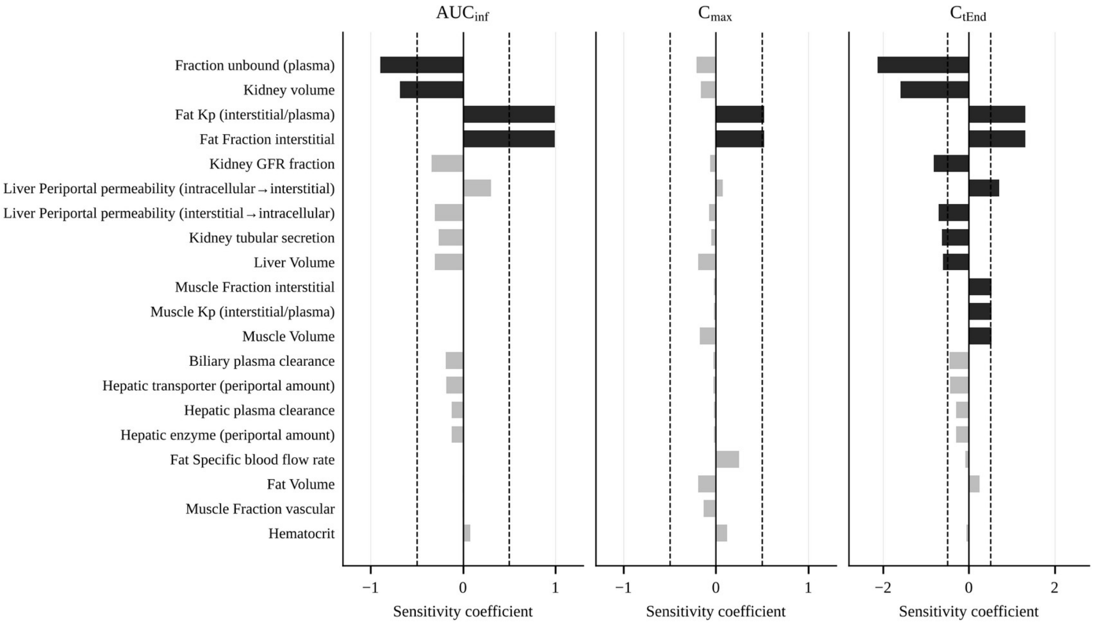


**Liver – Liver tissue (Condon 1986)**

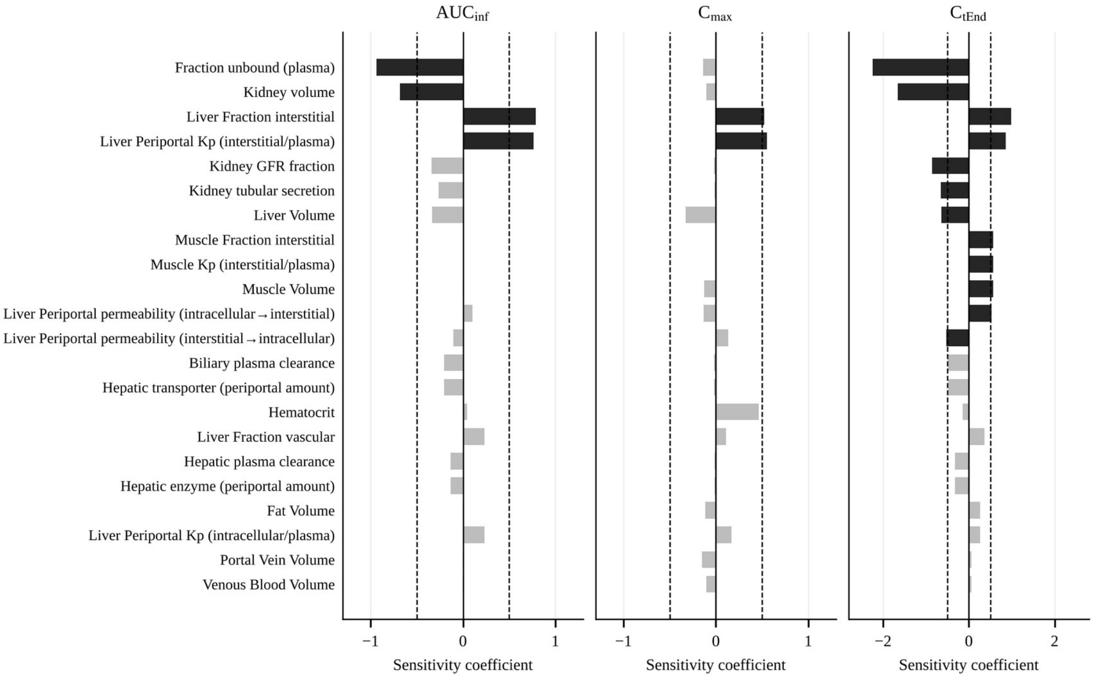

**Small intestine – total tissue (Condon 1986)**

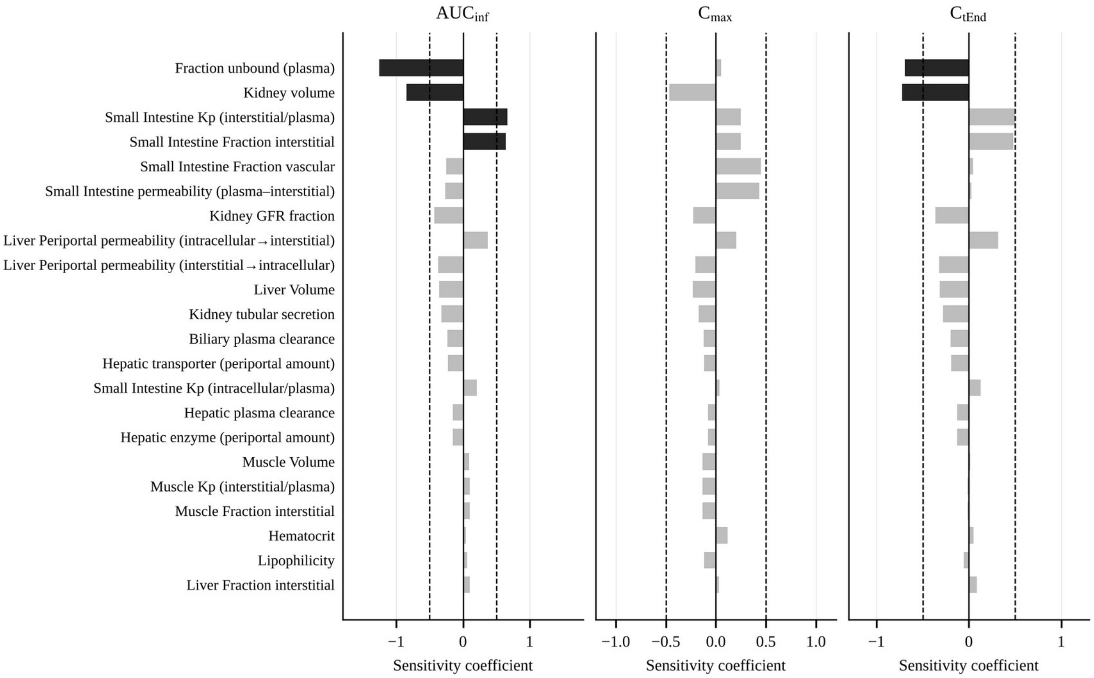

**Large intestine – total tissue (Condon 1986)**

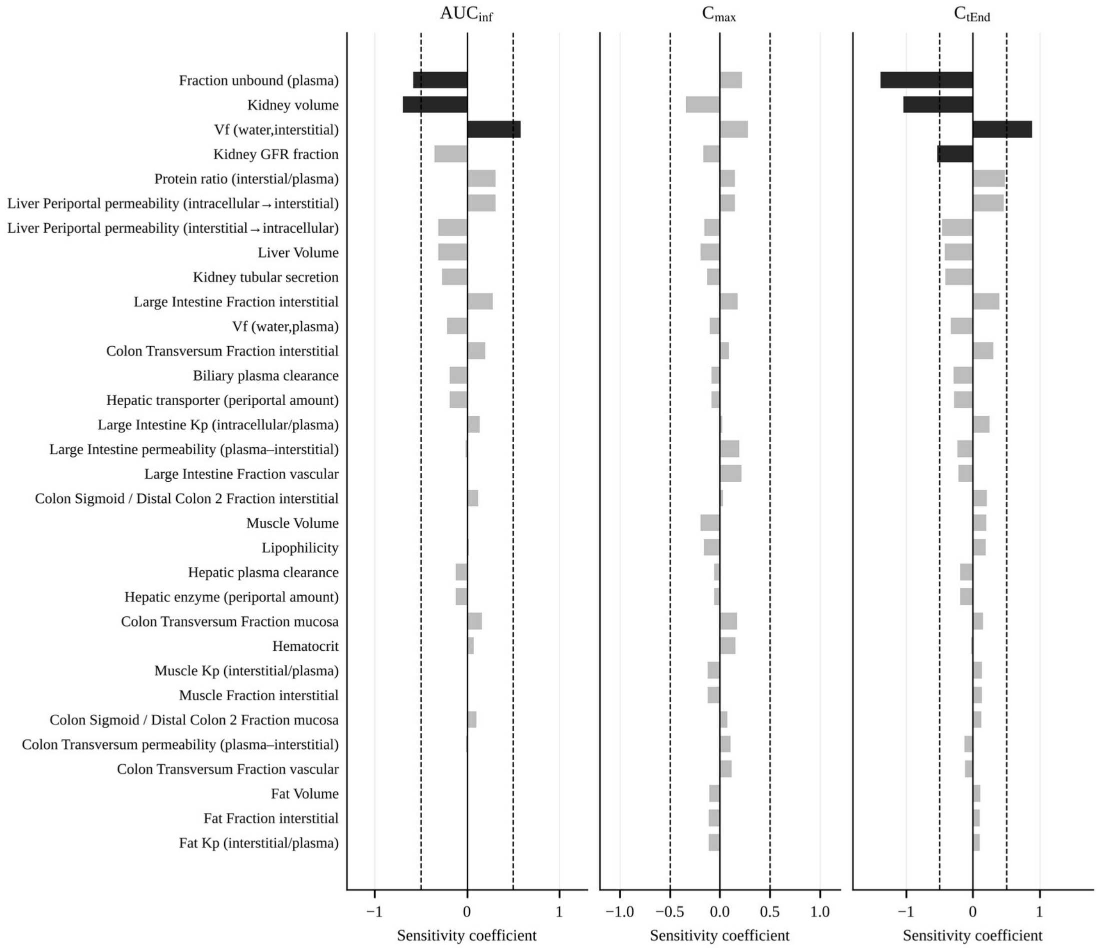

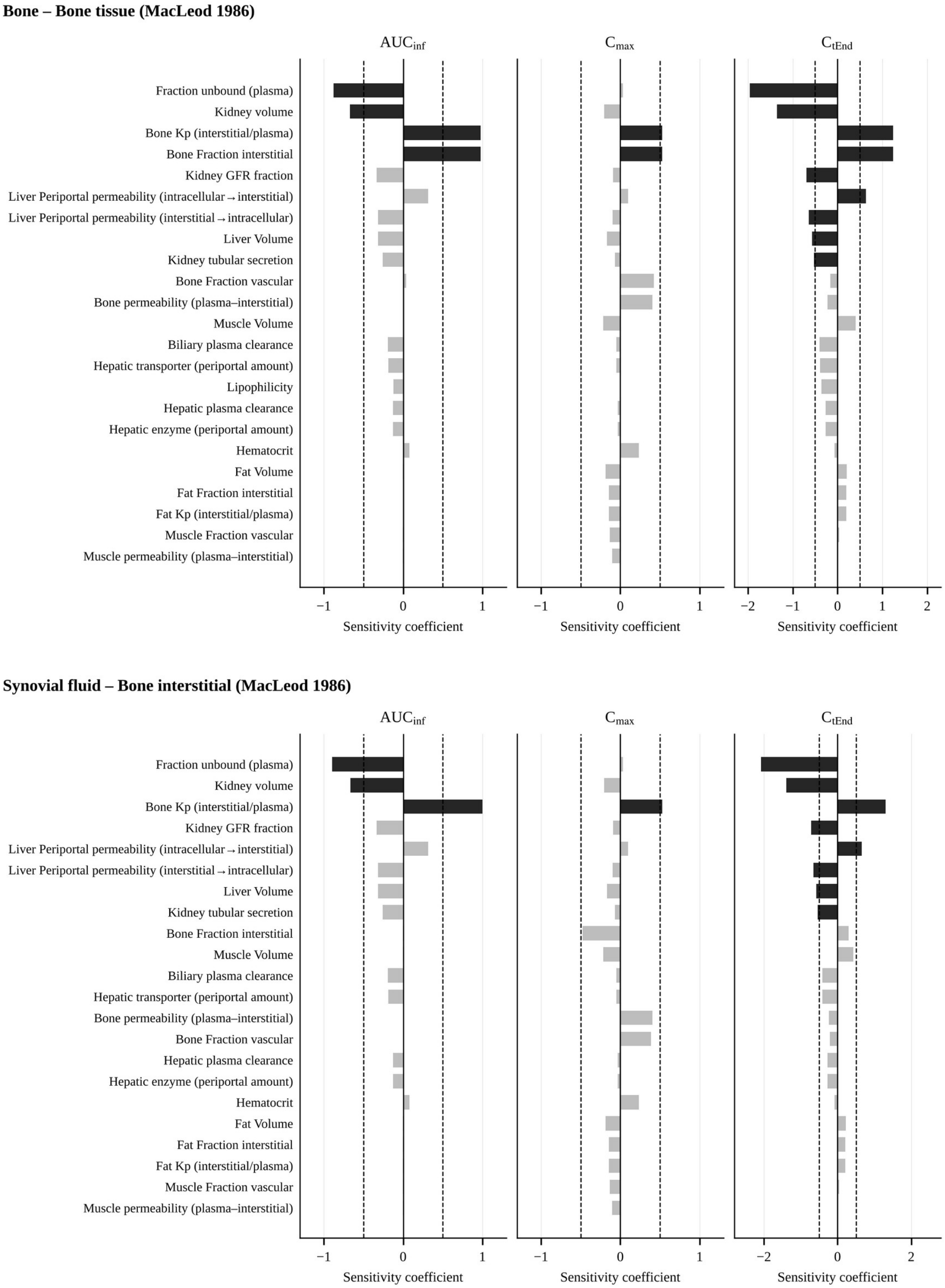



**Figure S3.** Local sensitivity analysis of aztreonam tissue and biological-fluid outputs, one panel per observed matrix; panel titles give the observed matrix, the mapped PK-Sim output and the study. Sensitivity coefficients were calculated in the corresponding tissue-study simulation (Table 3) for AUC (AUC over the simulated interval for CSF; AUC extrapolated to infinity otherwise), the maximum concentration (Cmax) and the concentration at the end of the simulation (CtEnd). Dark bars, $|S| \geq 0.5$;

grey bars, $0.1 \leq |S| < 0.5$; dashed lines, ±0.5. Parameters with $|S| \geq 0.1$ for AUC or Cmax, or $|S| \geq 0.5$ for CtEnd, are shown.

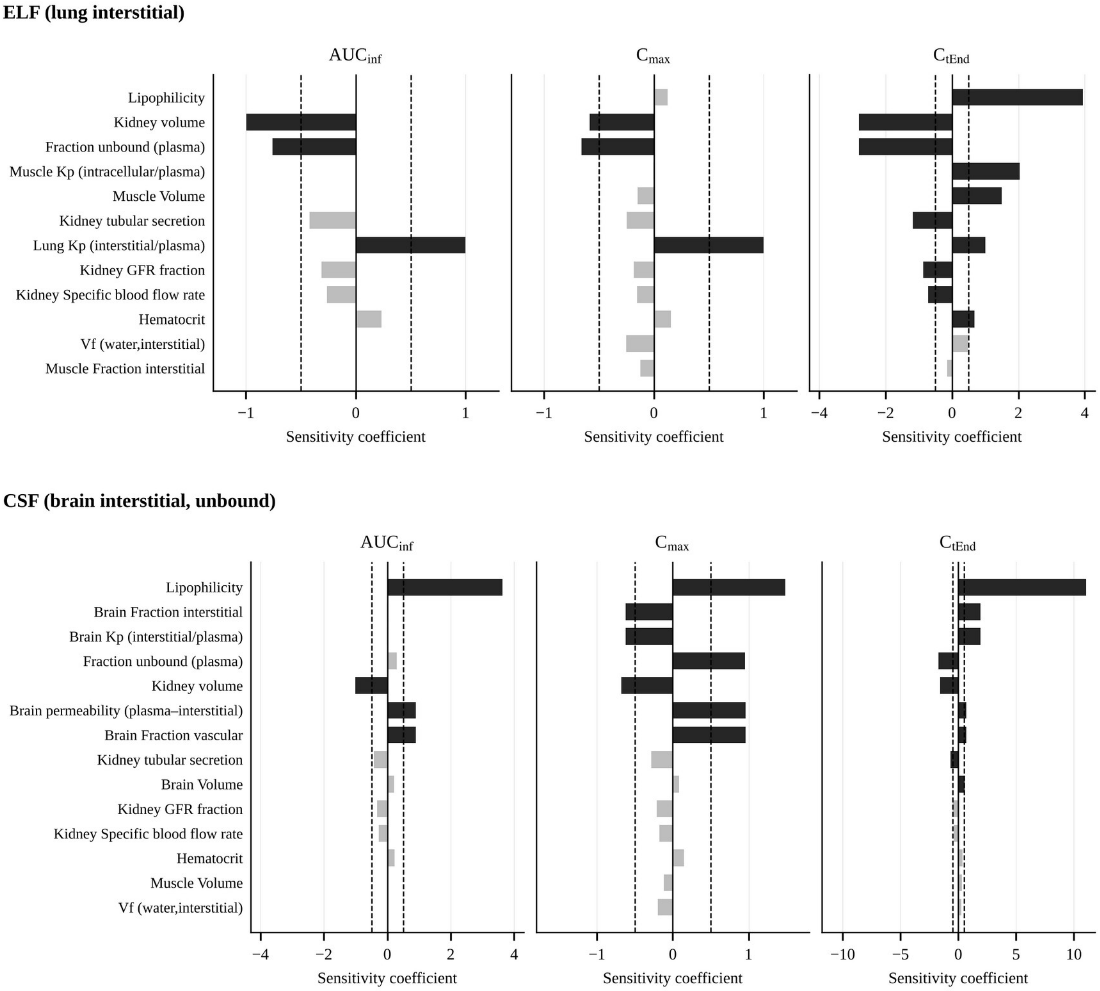


**Figure S4.** Local sensitivity analysis of avibactam outputs mapped to epithelial lining fluid (ELF; lung interstitial) and cerebrospinal fluid (CSF; unbound brain interstitial). Bars and selection criteria as in Figure S3.

**Table S1. Selected final aztreonam tissue distribution parameters for matrices evaluated in Table 3 of the main manuscript.**

| Organ | Kp (ISF/plasma) | Kp (cell/plasma) | P (cm/min) | Human evidence |
| --- | --- | --- | --- | --- |
| Bone | 0.40 | 0.03 | $1.00 \times 10^{-4}$ | MacLeod: bone and synovial fluid |
| Brain | 0.08 | 0.02 | $2.06 \times 10^{-9}$ [b] | Duma: CSF surrogate |
| Fat | 0.64 | 0.02 | $4.87 \times 10^{-3}$ | Condon: tissue data |
| Gonads | 1.80 | 0.03 | 100 | Madsen/Whitby: prostate surrogate; Beam: gynecologic tissue |
| Lung | 0.15 | 0.22 | $1.89 \times 10^{-6}$ | Boccazzi: bronchial secretion surrogate |
| Muscle | 0.70 | 0.03 | $3.00 \times 10^{-4}$ | Beam/Condon: tissue data |
| Small intestine | 1.00 | 0.03 | $5.00 \times 10^{-5}$ | Condon: tissue data |

| Organ | Kp (ISF/plasma) | Kp (cell/plasma) | P (cm/min) | Human evidence |
|---|---|---|---|---|
| Large intestine | PK-Sim calculated [a] | 0.03 | $1.00 \times 10^{-4}$ | Condon: tissue data |
| Liver (both zones) | 2.00 | 0.15 | 100 | Condon: tissue data |
| Skin | 0.90 | 0.08 | $1.00 \times 10^{-4}$ | Wise: blister fluid; Condon: tissue data |

Kp, partition coefficient; ISF, interstitial fluid; P, endothelial permeability. Values are from the final PK-Sim model. Additional model settings and tissue overrides outside the reported tissue evaluation (heart, kidney, stomach, pancreas and spleen) are not enumerated in this table. A permeability of 100 cm/min represents a rapid-exchange model setting. [a] PK-Sim-calculated partition coefficient. [b] PK-Sim-calculated permeability, not fixed in the model. Surrogate mappings do not establish anatomical equivalence.

**Table S2. Selected avibactam tissue distribution overrides for pulmonary and CNS outputs.**

| Parameter / Tissue | Unit | Value | Source / Rationale |
|---|---|---|---|
| Lung interstitial:plasma partition coefficient | / | 0.40 | Human ELF calibration[a] |
| Brain interstitial:plasma partition coefficient | / | 0.05 | Human CSF surrogate[b] |
| Lung endothelial permeability | cm/min | $5 \times 10^{-6}$ | Human ELF calibration[a] |
| Brain endothelial permeability | cm/min | $2.5 \times 10^{-9}$ | Human CSF calibration[c] |

Other tissues retained the PK-Sim-calculated interstitial/plasma Kp (approximately 0.92); non-CNS tissues except lung used rapid endothelial exchange (100 cm/min). Lung and brain overrides were used in the final model. [a] Calibrated to human epithelial lining fluid (ELF). [b] Calibrated model parameter, not a directly measured CSF/plasma ratio. [c] Fitted permeability. ELF and CSF are surrogate matrices for the mapped interstitial outputs.

**Table S3.** Local sensitivity coefficients of the parameters shown in Figure 6 and Figures S3 and S4 for the plasma, tissue and biological-fluid outputs of the aztreonam and avibactam PBPK models.

| Parameter | AUC | $C_{max}$ | $C_{tEnd}$ |
|---|---|---|---|
| **Aztreonam — Plasma (Swabb 1981, 4 g IV)** | | | |
| Fraction unbound (plasma) | −0.97 | −0.24 | −6.26 |
| Kidney volume | −0.74 | −0.10 | −3.21 |
| Skin Kp (interstitial/plasma) | 0.00 | −0.00 | 1.99 |
| Skin Fraction interstitial | 0.00 | −0.00 | 1.99 |
| Kidney GFR fraction | −0.38 | −0.04 | −1.69 |
| Muscle Fraction interstitial | 0.00 | −0.01 | 1.43 |
| Muscle Kp (interstitial/plasma) | 0.00 | −0.01 | 1.43 |
| Kidney tubular secretion | −0.29 | −0.03 | −1.29 |
| Liver Periportal permeability (interstitial→intracellular) | −0.29 | −0.06 | −1.27 |
| Liver Periportal permeability (intracellular→interstitial) | 0.29 | 0.06 | 1.26 |
| Skin permeability (plasma–interstitial) | 0.00 | −0.03 | −1.25 |
| Skin Fraction vascular | 0.01 | 0.01 | −1.23 |
| Muscle Volume | 0.01 | −0.14 | 1.20 |
| Liver Volume | −0.29 | −0.24 | −1.09 |
| Biliary plasma clearance | −0.18 | −0.01 | −0.80 |
| Hepatic transporter (periportal amount) | −0.17 | −0.01 | −0.79 |
| Skin Volume | 0.00 | −0.02 | 0.66 |
| Hepatic plasma clearance | −0.12 | −0.00 | −0.53 |
| Hepatic enzyme (periportal amount) | −0.12 | −0.00 | −0.52 |
| Fat Volume | 0.00 | −0.16 | 0.51 |
| Liver Fraction interstitial | 0.07 | −0.14 | 0.45 |
| Hematocrit | 0.03 | 0.40 | −0.10 |
| Muscle Fraction vascular | 0.01 | −0.14 | −0.16 |
| Liver Periportal Kp (interstitial/plasma) | 0.00 | −0.15 | 0.14 |
| Portal Vein Volume | 0.00 | −0.13 | 0.12 |
| **Aztreonam — Skin blister fluid – Skin interstitial (Wise 1982)** | | | |
| Fraction unbound (plasma) | −0.92 | 0.02 | −7.38 |
| Skin Kp (interstitial/plasma) | 1.00 | 0.39 | 5.38 |

| **Parameter** | **AUC** | $\mathbf{C_{max}}$ | $\mathbf{C_{tEnd}}$ |
| --- | --- | --- | --- |
| Skin Fraction interstitial | 0.00 | −0.61 | 4.32 |
| Skin permeability (plasma–interstitial) | 0.00 | 0.56 | −3.72 |
| Skin Fraction vascular | 0.00 | 0.56 | −3.70 |
| Kidney volume | −0.70 | −0.41 | −2.36 |
| Kidney GFR fraction | −0.35 | −0.20 | −1.22 |
| Liver Periportal permeability (interstitial→intracellular) | −0.29 | −0.17 | −0.97 |
| Liver Periportal permeability (intracellular→interstitial) | 0.29 | 0.17 | 0.97 |
| Kidney tubular secretion | −0.27 | −0.15 | −0.94 |
| Muscle Fraction interstitial | 0.00 | −0.14 | 0.93 |
| Muscle Kp (interstitial/plasma) | 0.00 | −0.14 | 0.93 |
| Liver Volume | −0.29 | −0.20 | −0.83 |
| Muscle Volume | 0.00 | −0.18 | 0.81 |
| Biliary plasma clearance | −0.17 | −0.10 | −0.61 |
| Hepatic transporter (periportal amount) | −0.17 | −0.10 | −0.60 |
| Hepatic plasma clearance | −0.12 | −0.06 | −0.40 |
| Hepatic enzyme (periportal amount) | −0.11 | −0.06 | −0.40 |
| Hematocrit | 0.08 | 0.11 | 0.01 |
| **Aztreonam — CSF – Brain interstitial, unbound (Duma 1984) [a]** | | | |
| Lipophilicity | −6.54 | −6.76 | −5.91 |
| Fraction unbound (plasma) | 1.08 | 1.08 | 0.93 |
| Brain Fraction interstitial | −0.93 | −0.95 | −0.86 |
| Brain Kp (interstitial/plasma) | −0.93 | −0.95 | −0.86 |
| Brain Fraction vascular | 0.93 | 0.95 | 0.86 |
| Kidney volume | −0.65 | −0.68 | −0.71 |
| Kidney GFR fraction | −0.33 | −0.34 | −0.36 |
| Liver Volume | −0.28 | −0.28 | −0.29 |
| Liver Periportal permeability (intracellular→interstitial) | 0.27 | 0.28 | 0.29 |
| Liver Periportal permeability (interstitial→intracellular) | −0.27 | −0.28 | −0.29 |
| Kidney tubular secretion | −0.25 | −0.26 | −0.27 |
| Biliary plasma clearance | −0.16 | −0.17 | −0.18 |
| Hepatic transporter (periportal amount) | −0.16 | −0.17 | −0.17 |
| Hepatic plasma clearance | −0.11 | −0.11 | −0.12 |
| Hepatic enzyme (periportal amount) | −0.11 | −0.11 | −0.12 |
| **Aztreonam — Bronchial secretion – Lung interstitial (Boccazzi 1989)** | | | |
| Fraction unbound (plasma) | −0.91 | 0.05 | −6.40 |
| Kidney volume | −0.69 | −0.30 | −2.97 |
| Skin Fraction interstitial | 0.00 | −0.00 | 2.00 |
| Skin Kp (interstitial/plasma) | 0.00 | −0.00 | 2.00 |
| Kidney GFR fraction | −0.35 | −0.14 | −1.55 |
| Lung Kp (interstitial/plasma) | 1.00 | 0.47 | 1.45 |
| Liver Periportal permeability (interstitial→intracellular) | −0.30 | −0.13 | −1.30 |
| Liver Periportal permeability (intracellular→interstitial) | 0.30 | 0.13 | 1.29 |
| Skin permeability (plasma–interstitial) | 0.00 | −0.02 | −1.21 |
| Muscle Fraction interstitial | 0.00 | −0.10 | 1.20 |
| Muscle Kp (interstitial/plasma) | 0.00 | −0.10 | 1.20 |
| Skin Fraction vascular | 0.00 | −0.02 | −1.19 |
| Kidney tubular secretion | −0.27 | −0.11 | −1.18 |
| Liver Volume | −0.30 | −0.18 | −1.11 |
| Muscle Volume | 0.00 | −0.22 | 1.04 |
| Biliary plasma clearance | −0.18 | −0.07 | −0.81 |
| Hepatic transporter (periportal amount) | −0.18 | −0.07 | −0.81 |
| Skin Volume | 0.00 | −0.03 | 0.76 |
| Hepatic plasma clearance | −0.12 | −0.05 | −0.54 |
| Hepatic enzyme (periportal amount) | −0.12 | −0.05 | −0.53 |
| Lung Fraction interstitial | 0.00 | −0.53 | 0.45 |
| Lung permeability (plasma–interstitial) | 0.00 | 0.52 | −0.44 |
| Lung Fraction vascular | 0.00 | 0.50 | −0.35 |

| Parameter | AUC | $C_{max}$ | $C_{tEnd}$ |
| --- | --- | --- | --- |
| Fat Volume | 0.00 | −0.12 | 0.42 |
| Fat Fraction interstitial | 0.00 | −0.12 | 0.40 |
| Fat Kp (interstitial/plasma) | 0.00 | −0.12 | 0.40 |
| Hematocrit | 0.08 | 0.19 | −0.11 |
| Muscle Fraction vascular | 0.00 | −0.10 | −0.12 |
| **Aztreonam — Prostate – Gonads tissue (Madsen 1984)** | | | |
| Fraction unbound (plasma) | −0.85 | −0.18 | −1.05 |
| Gonads Kp (interstitial/plasma) | 0.98 | 0.99 | 1.00 |
| Muscle Kp (interstitial/plasma) | 0.03 | −0.44 | 0.17 |
| Kidney tubular secretion | −0.39 | −0.15 | −0.43 |
| Kidney GFR fraction | −0.35 | −0.14 | −0.39 |
| Muscle permeability (plasma–interstitial) | −0.02 | 0.19 | −0.14 |
| Fat Kp (interstitial/plasma) | 0.01 | −0.15 | 0.03 |
| Lipophilicity | −0.13 | −0.01 | −0.13 |
| **Aztreonam — Prostate – Gonads tissue (Whitby 1989)** | | | |
| Fraction unbound (plasma) | −0.87 | −0.16 | −1.62 |
| Kidney volume | −0.67 | −0.10 | −1.29 |
| Gonads Kp (interstitial/plasma) | 0.97 | 0.73 | 0.94 |
| Gonads Fraction interstitial | 0.97 | 0.73 | 0.94 |
| Kidney GFR fraction | −0.33 | −0.02 | −0.66 |
| Liver Periportal permeability (intracellular→interstitial) | 0.31 | 0.04 | 0.60 |
| Liver Periportal permeability (interstitial→intracellular) | −0.31 | −0.04 | −0.60 |
| Liver Volume | −0.32 | −0.16 | −0.55 |
| Lipophilicity | −0.21 | 0.01 | −0.52 |
| Kidney tubular secretion | −0.26 | −0.02 | −0.50 |
| Biliary plasma clearance | −0.19 | −0.01 | −0.38 |
| Hepatic transporter (periportal amount) | −0.19 | −0.01 | −0.37 |
| Muscle Volume | 0.00 | −0.15 | 0.35 |
| Hematocrit | 0.09 | 0.35 | −0.04 |
| Gonads Specific blood flow rate | 0.00 | 0.33 | −0.02 |
| Hepatic plasma clearance | −0.13 | −0.01 | −0.25 |
| Hepatic enzyme (periportal amount) | −0.12 | −0.01 | −0.25 |
| Fat Volume | 0.00 | −0.20 | 0.23 |
| Fat Specific blood flow rate | 0.00 | −0.12 | −0.01 |
| Muscle Fraction vascular | −0.00 | −0.12 | 0.04 |
| **Aztreonam — Skeletal muscle – Muscle tissue (Beam 1986)** | | | |
| Fraction unbound (plasma) | −0.89 | −0.01 | −1.54 |
| Muscle Fraction interstitial | 1.00 | 0.44 | 1.42 |
| Muscle Kp (interstitial/plasma) | 1.00 | 0.44 | 1.42 |
| Kidney volume | −0.67 | −0.24 | −0.98 |
| Kidney GFR fraction | −0.34 | −0.11 | −0.50 |
| Liver Periportal permeability (intracellular→interstitial) | 0.30 | 0.11 | 0.44 |
| Liver Periportal permeability (interstitial→intracellular) | −0.30 | −0.11 | −0.44 |
| Liver Volume | −0.30 | −0.17 | −0.40 |
| Kidney tubular secretion | −0.26 | −0.09 | −0.38 |
| Muscle permeability (plasma–interstitial) | −0.00 | 0.32 | −0.25 |
| Muscle Fraction vascular | 0.02 | 0.31 | −0.20 |
| Biliary plasma clearance | −0.18 | −0.06 | −0.28 |
| Hepatic transporter (periportal amount) | −0.18 | −0.06 | −0.27 |
| Muscle Volume | 0.00 | −0.21 | 0.16 |
| Hepatic plasma clearance | −0.12 | −0.04 | −0.18 |
| Hepatic enzyme (periportal amount) | −0.12 | −0.04 | −0.18 |
| Fat Volume | −0.00 | −0.17 | 0.12 |
| Hematocrit | 0.08 | 0.16 | 0.01 |
| Fat Kp (interstitial/plasma) | 0.00 | −0.15 | 0.10 |
| Fat Fraction interstitial | 0.00 | −0.15 | 0.10 |
| **Aztreonam — Sternum – Bone tissue (Beam 1986)** | | | |

| Parameter | AUC | $C_{max}$ | $C_{tEnd}$ |
| --- | --- | --- | --- |
| Fraction unbound (plasma) | −0.87 | 0.03 | −1.53 |
| Bone Kp (interstitial/plasma) | 0.98 | 0.52 | 1.29 |
| Bone Fraction interstitial | 0.98 | 0.52 | 1.29 |
| Kidney volume | −0.67 | −0.21 | −1.04 |
| Kidney GFR fraction | −0.34 | −0.10 | −0.53 |
| Liver Periportal permeability (intracellular→interstitial) | 0.30 | 0.10 | 0.47 |
| Liver Periportal permeability (interstitial→intracellular) | −0.30 | −0.10 | −0.47 |
| Bone Fraction vascular | 0.04 | 0.43 | −0.20 |
| Liver Volume | −0.30 | −0.17 | −0.42 |
| Bone permeability (plasma–interstitial) | 0.01 | 0.41 | −0.26 |
| Kidney tubular secretion | −0.26 | −0.07 | −0.41 |
| Biliary plasma clearance | −0.18 | −0.05 | −0.29 |
| Hepatic transporter (periportal amount) | −0.18 | −0.05 | −0.29 |
| Hematocrit | 0.08 | 0.22 | −0.03 |
| Muscle Volume | 0.00 | −0.21 | 0.20 |
| Fat Volume | −0.00 | −0.19 | 0.14 |
| Hepatic plasma clearance | −0.12 | −0.03 | −0.19 |
| Hepatic enzyme (periportal amount) | −0.12 | −0.03 | −0.19 |
| Fat Kp (interstitial/plasma) | 0.00 | −0.15 | 0.12 |
| Fat Fraction interstitial | 0.00 | −0.15 | 0.12 |
| Muscle Fraction vascular | 0.00 | −0.13 | 0.11 |
| Muscle permeability (plasma–interstitial) | 0.00 | −0.10 | 0.09 |
| **Aztreonam — Ovary / myometrium – Gonads tissue (Beam 1986)** | | | |
| Fraction unbound (plasma) | −0.88 | −0.17 | −1.42 |
| Kidney volume | −0.68 | −0.11 | −1.16 |
| Gonads Kp (interstitial/plasma) | 0.98 | 0.75 | 0.97 |
| Gonads Fraction interstitial | 0.98 | 0.75 | 0.97 |
| Kidney GFR fraction | −0.34 | −0.03 | −0.59 |
| Liver Periportal permeability (intracellular→interstitial) | 0.30 | 0.05 | 0.52 |
| Liver Periportal permeability (interstitial→intracellular) | −0.30 | −0.05 | −0.52 |
| Liver Volume | −0.31 | −0.20 | −0.46 |
| Kidney tubular secretion | −0.26 | −0.02 | −0.45 |
| Biliary plasma clearance | −0.18 | −0.01 | −0.33 |
| Hematocrit | 0.08 | 0.32 | −0.05 |
| Hepatic transporter (periportal amount) | −0.18 | −0.01 | −0.32 |
| Lipophilicity | −0.15 | 0.01 | −0.31 |
| Gonads Specific blood flow rate | 0.00 | 0.30 | −0.02 |
| Muscle Volume | 0.00 | −0.14 | 0.28 |
| Hepatic plasma clearance | −0.12 | −0.01 | −0.22 |
| Hepatic enzyme (periportal amount) | −0.12 | −0.01 | −0.21 |
| Fat Volume | −0.00 | −0.16 | 0.17 |
| Muscle Fraction vascular | −0.01 | −0.11 | 0.09 |
| Liver Periportal Kp (interstitial/plasma) | 0.00 | −0.11 | 0.05 |
| **Aztreonam — Skeletal muscle – Muscle tissue (Condon 1986)** | | | |
| Fraction unbound (plasma) | −0.90 | −0.01 | −2.27 |
| Muscle Kp (interstitial/plasma) | 1.00 | 0.43 | 1.84 |
| Muscle Fraction interstitial | 1.00 | 0.43 | 1.84 |
| Kidney volume | −0.68 | −0.25 | −1.46 |
| Kidney GFR fraction | −0.34 | −0.12 | −0.75 |
| Liver Periportal permeability (intracellular→interstitial) | 0.30 | 0.11 | 0.65 |
| Liver Periportal permeability (interstitial→intracellular) | −0.30 | −0.11 | −0.65 |
| Kidney tubular secretion | −0.26 | −0.09 | −0.57 |
| Liver Volume | −0.30 | −0.18 | −0.56 |
| Muscle Volume | 0.00 | −0.21 | 0.45 |
| Biliary plasma clearance | −0.18 | −0.06 | −0.41 |
| Hepatic transporter (periportal amount) | −0.18 | −0.06 | −0.40 |
| Muscle permeability (plasma–interstitial) | 0.00 | 0.33 | −0.38 |

| **Parameter** | **AUC** | $\mathbf{C_{max}}$ | $\mathbf{C_{tEnd}}$ |
|---|---|---|---|
| Muscle Fraction vascular | 0.03 | 0.33 | −0.30 |
| Hepatic plasma clearance | −0.12 | −0.04 | −0.27 |
| Hepatic enzyme (periportal amount) | −0.12 | −0.04 | −0.27 |
| Fat Volume | −0.00 | −0.16 | 0.22 |
| Fat Fraction interstitial | 0.00 | −0.14 | 0.21 |
| Fat Kp (interstitial/plasma) | 0.00 | −0.14 | 0.21 |
| Hematocrit | 0.08 | 0.16 | −0.05 |
| **Aztreonam — Fat – Fat tissue (Condon 1986)** | | | |
| Fraction unbound (plasma) | −0.90 | −0.21 | −2.12 |
| Kidney volume | −0.68 | −0.16 | −1.60 |
| Fat Kp (interstitial/plasma) | 0.99 | 0.52 | 1.31 |
| Fat Fraction interstitial | 0.99 | 0.52 | 1.31 |
| Kidney GFR fraction | −0.34 | −0.06 | −0.82 |
| Liver Periportal permeability (intracellular→interstitial) | 0.30 | 0.07 | 0.71 |
| Liver Periportal permeability (interstitial→intracellular) | −0.30 | −0.07 | −0.71 |
| Kidney tubular secretion | −0.26 | −0.05 | −0.63 |
| Liver Volume | −0.30 | −0.19 | −0.60 |
| Muscle Fraction interstitial | 0.00 | −0.02 | 0.53 |
| Muscle Kp (interstitial/plasma) | 0.00 | −0.02 | 0.53 |
| Muscle Volume | 0.00 | −0.17 | 0.53 |
| Biliary plasma clearance | −0.18 | −0.03 | −0.45 |
| Hepatic transporter (periportal amount) | −0.18 | −0.03 | −0.44 |
| Hepatic plasma clearance | −0.12 | −0.02 | −0.29 |
| Hepatic enzyme (periportal amount) | −0.12 | −0.02 | −0.29 |
| Fat Specific blood flow rate | 0.00 | 0.25 | −0.08 |
| Fat Volume | −0.00 | −0.19 | 0.25 |
| Muscle Fraction vascular | −0.00 | −0.13 | 0.01 |
| Hematocrit | 0.08 | 0.12 | −0.06 |
| **Aztreonam — Liver – Liver tissue (Condon 1986)** | | | |
| Fraction unbound (plasma) | −0.94 | −0.14 | −2.24 |
| Kidney volume | −0.68 | −0.10 | −1.65 |
| Liver Fraction interstitial | 0.79 | 0.52 | 0.99 |
| Liver Periportal Kp (interstitial/plasma) | 0.77 | 0.55 | 0.86 |
| Kidney GFR fraction | −0.34 | −0.02 | −0.85 |
| Kidney tubular secretion | −0.26 | −0.02 | −0.65 |
| Liver Volume | −0.33 | −0.33 | −0.65 |
| Muscle Fraction interstitial | 0.00 | −0.00 | 0.57 |
| Muscle Kp (interstitial/plasma) | 0.00 | −0.00 | 0.57 |
| Muscle Volume | 0.00 | −0.13 | 0.56 |
| Liver Periportal permeability (intracellular→interstitial) | 0.10 | −0.13 | 0.53 |
| Liver Periportal permeability (interstitial→intracellular) | −0.10 | 0.13 | −0.53 |
| Biliary plasma clearance | −0.20 | −0.02 | −0.48 |
| Hepatic transporter (periportal amount) | −0.20 | −0.02 | −0.48 |
| Hematocrit | 0.05 | 0.46 | −0.15 |
| Liver Fraction vascular | 0.23 | 0.11 | 0.37 |
| Hepatic plasma clearance | −0.14 | −0.01 | −0.32 |
| Hepatic enzyme (periportal amount) | −0.13 | −0.01 | −0.32 |
| Fat Volume | −0.00 | −0.11 | 0.27 |
| Liver Periportal Kp (intracellular/plasma) | 0.23 | 0.17 | 0.26 |
| Portal Vein Volume | 0.00 | −0.15 | 0.06 |
| Venous Blood Volume | 0.00 | −0.10 | 0.06 |
| **Aztreonam — Small intestine – total tissue (Condon 1986)** | | | |
| Fraction unbound (plasma) | −1.25 | 0.05 | −0.69 |
| Kidney volume | −0.84 | −0.46 | −0.72 |
| Small Intestine Kp (interstitial/plasma) | 0.66 | 0.25 | 0.50 |
| Small Intestine Fraction interstitial | 0.64 | 0.25 | 0.48 |
| Small Intestine Fraction vascular | −0.25 | 0.45 | 0.05 |

| Parameter | AUC | $C_{max}$ | $C_{tEnd}$ |
| --- | --- | --- | --- |
| Small Intestine permeability (plasma–interstitial) | −0.27 | 0.43 | 0.03 |
| Kidney GFR fraction | −0.43 | −0.23 | −0.36 |
| Liver Periportal permeability (intracellular→interstitial) | 0.37 | 0.20 | 0.32 |
| Liver Periportal permeability (interstitial→intracellular) | −0.37 | −0.20 | −0.32 |
| Liver Volume | −0.36 | −0.23 | −0.31 |
| Kidney tubular secretion | −0.33 | −0.17 | −0.28 |
| Biliary plasma clearance | −0.23 | −0.12 | −0.20 |
| Hepatic transporter (periportal amount) | −0.23 | −0.12 | −0.19 |
| Small Intestine Kp (intracellular/plasma) | 0.21 | 0.03 | 0.13 |
| Hepatic plasma clearance | −0.15 | −0.08 | −0.13 |
| Hepatic enzyme (periportal amount) | −0.15 | −0.08 | −0.13 |
| Muscle Volume | 0.10 | −0.13 | 0.02 |
| Muscle Kp (interstitial/plasma) | 0.10 | −0.13 | −0.01 |
| Muscle Fraction interstitial | 0.10 | −0.13 | −0.01 |
| Hematocrit | 0.04 | 0.12 | 0.05 |
| Lipophilicity | 0.06 | −0.12 | −0.06 |
| Liver Fraction interstitial | 0.11 | 0.03 | 0.08 |
| **Aztreonam — Large intestine – total tissue (Condon 1986)** | | | |
| Fraction unbound (plasma) | −0.58 | 0.22 | −1.38 |
| Kidney volume | −0.69 | −0.34 | −1.04 |
| Vf (water,interstitial) | 0.58 | 0.28 | 0.89 |
| Kidney GFR fraction | −0.35 | −0.17 | −0.53 |
| Protein ratio (interstial/plasma) | 0.31 | 0.15 | 0.48 |
| Liver Periportal permeability (intracellular→interstitial) | 0.31 | 0.15 | 0.46 |
| Liver Periportal permeability (interstitial→intracellular) | −0.31 | −0.15 | −0.46 |
| Liver Volume | −0.31 | −0.20 | −0.42 |
| Kidney tubular secretion | −0.27 | −0.13 | −0.41 |
| Large Intestine Fraction interstitial | 0.28 | 0.18 | 0.40 |
| Vf (water,plasma) | −0.21 | −0.10 | −0.33 |
| Colon Transversum Fraction interstitial | 0.20 | 0.09 | 0.31 |
| Biliary plasma clearance | −0.19 | −0.09 | −0.29 |
| Hepatic transporter (periportal amount) | −0.18 | −0.09 | −0.28 |
| Large Intestine Kp (intracellular/plasma) | 0.14 | 0.02 | 0.25 |
| Large Intestine permeability (plasma–interstitial) | −0.01 | 0.20 | −0.23 |
| Large Intestine Fraction vascular | 0.00 | 0.21 | −0.22 |
| Colon Sigmoid / Distal Colon 2 Fraction interstitial | 0.12 | 0.03 | 0.21 |
| Muscle Volume | 0.01 | −0.19 | 0.20 |
| Lipophilicity | 0.02 | −0.16 | 0.20 |
| Hepatic plasma clearance | −0.12 | −0.06 | −0.19 |
| Hepatic enzyme (periportal amount) | −0.12 | −0.06 | −0.19 |
| Colon Transversum Fraction mucosa | 0.16 | 0.17 | 0.16 |
| Hematocrit | 0.07 | 0.15 | −0.03 |
| Muscle Kp (interstitial/plasma) | 0.01 | −0.12 | 0.14 |
| Muscle Fraction interstitial | 0.01 | −0.12 | 0.14 |
| Colon Sigmoid / Distal Colon 2 Fraction mucosa | 0.10 | 0.08 | 0.13 |
| Colon Transversum permeability (plasma–interstitial) | −0.01 | 0.11 | −0.12 |
| Colon Transversum Fraction vascular | 0.00 | 0.12 | −0.12 |
| Fat Volume | 0.00 | −0.11 | 0.11 |
| Fat Fraction interstitial | 0.00 | −0.11 | 0.10 |
| Fat Kp (interstitial/plasma) | 0.00 | −0.11 | 0.10 |
| **Aztreonam — Bone – Bone tissue (MacLeod 1986)** | | | |
| Fraction unbound (plasma) | −0.88 | 0.03 | −1.95 |
| Kidney volume | −0.67 | −0.20 | −1.35 |
| Bone Kp (interstitial/plasma) | 0.98 | 0.53 | 1.24 |
| Bone Fraction interstitial | 0.98 | 0.53 | 1.24 |
| Kidney GFR fraction | −0.33 | −0.09 | −0.69 |
| Liver Periportal permeability (intracellular→interstitial) | 0.31 | 0.10 | 0.64 |

| **Parameter** | **AUC** | $\mathbf{C_{max}}$ | $\mathbf{C_{tEnd}}$ |
| --- | --- | --- | --- |
| Liver Periportal permeability (interstitial→intracellular) | −0.31 | −0.10 | −0.64 |
| Liver Volume | −0.32 | −0.17 | −0.56 |
| Kidney tubular secretion | −0.26 | −0.07 | −0.53 |
| Bone Fraction vascular | 0.04 | 0.42 | −0.16 |
| Bone permeability (plasma–interstitial) | 0.00 | 0.40 | −0.22 |
| Muscle Volume | 0.00 | −0.21 | 0.40 |
| Biliary plasma clearance | −0.19 | −0.05 | −0.40 |
| Hepatic transporter (periportal amount) | −0.19 | −0.05 | −0.39 |
| Lipophilicity | −0.12 | 0.01 | −0.36 |
| Hepatic plasma clearance | −0.13 | −0.03 | −0.26 |
| Hepatic enzyme (periportal amount) | −0.12 | −0.03 | −0.26 |
| Hematocrit | 0.08 | 0.23 | −0.07 |
| Fat Volume | −0.00 | −0.19 | 0.21 |
| Fat Fraction interstitial | 0.00 | −0.14 | 0.20 |
| Fat Kp (interstitial/plasma) | 0.00 | −0.14 | 0.20 |
| Muscle Fraction vascular | −0.00 | −0.13 | 0.04 |
| Muscle permeability (plasma–interstitial) | −0.00 | −0.10 | 0.00 |
| **Aztreonam — Synovial fluid – Bone interstitial (MacLeod 1986)** | | | |
| Fraction unbound (plasma) | −0.89 | 0.03 | −2.07 |
| Kidney volume | −0.67 | −0.20 | −1.39 |
| Bone Kp (interstitial/plasma) | 1.00 | 0.53 | 1.31 |
| Kidney GFR fraction | −0.33 | −0.09 | −0.71 |
| Liver Periportal permeability (intracellular→interstitial) | 0.31 | 0.10 | 0.66 |
| Liver Periportal permeability (interstitial→intracellular) | −0.31 | −0.10 | −0.66 |
| Liver Volume | −0.32 | −0.17 | −0.58 |
| Kidney tubular secretion | −0.25 | −0.07 | −0.54 |
| Bone Fraction interstitial | −0.00 | −0.47 | 0.30 |
| Muscle Volume | 0.00 | −0.21 | 0.43 |
| Biliary plasma clearance | −0.19 | −0.05 | −0.41 |
| Hepatic transporter (periportal amount) | −0.19 | −0.05 | −0.41 |
| Bone permeability (plasma–interstitial) | 0.00 | 0.40 | −0.23 |
| Bone Fraction vascular | 0.00 | 0.39 | −0.20 |
| Hepatic plasma clearance | −0.13 | −0.03 | −0.27 |
| Hepatic enzyme (periportal amount) | −0.12 | −0.03 | −0.27 |
| Hematocrit | 0.08 | 0.23 | −0.08 |
| Fat Volume | −0.00 | −0.19 | 0.22 |
| Fat Fraction interstitial | −0.00 | −0.14 | 0.21 |
| Fat Kp (interstitial/plasma) | −0.00 | −0.14 | 0.21 |
| Muscle Fraction vascular | −0.00 | −0.13 | 0.04 |
| Muscle permeability (plasma–interstitial) | −0.00 | −0.10 | 0.00 |
| **Avibactam — Plasma** | | | |
| Lipophilicity | 0.00 | 0.19 | 4.60 |
| Fraction unbound (plasma) | −0.76 | −0.62 | −2.91 |
| Kidney volume | −1.00 | −0.39 | −2.69 |
| Muscle Kp (intracellular/plasma) | 0.00 | −0.00 | 2.23 |
| Muscle volume | 0.00 | −0.22 | 1.47 |
| Kidney tubular secretion | −0.42 | −0.16 | −1.12 |
| Kidney GFR fraction | −0.31 | −0.12 | −0.83 |
| Hematocrit | 0.24 | 0.12 | 0.76 |
| Kidney specific blood flow rate | −0.27 | −0.10 | −0.71 |
| Vf (water, interstitial) | 0.00 | −0.43 | 0.47 |
| Muscle Fraction interstitial | 0.00 | −0.20 | −0.19 |
| Vf (water, plasma) | 0.00 | 0.16 | −0.17 |
| Fat volume | 0.00 | −0.12 | 0.15 |
| **Avibactam — ELF (lung interstitial)** | | | |
| Lipophilicity | 0.00 | 0.12 | 3.95 |
| Kidney volume | −1.00 | −0.58 | −2.81 |

| Parameter | AUC | $C_{max}$ | $C_{tEnd}$ |
| --- | --- | --- | --- |
| Fraction unbound (plasma) | –0.76 | –0.66 | –2.80 |
| Muscle Kp (intracellular/plasma) | 0.00 | –0.00 | 2.04 |
| Muscle volume | –0.00 | –0.15 | 1.50 |
| Kidney tubular secretion | –0.42 | –0.25 | –1.18 |
| Lung Kp (interstitial/plasma) | 1.00 | 1.00 | 1.00 |
| Kidney GFR fraction | –0.31 | –0.18 | –0.87 |
| Kidney specific blood flow rate | –0.26 | –0.15 | –0.72 |
| Hematocrit | 0.23 | 0.16 | 0.68 |
| Vf (water, interstitial) | –0.00 | –0.25 | 0.48 |
| Muscle Fraction interstitial | 0.00 | –0.12 | –0.14 |
| **Avibactam — CSF (unbound brain interstitial)** | | | |
| Lipophilicity | 3.64 | 1.48 | 11.04 |
| Brain Fraction interstitial | –0.01 | –0.62 | 1.92 |
| Brain Kp (interstitial/plasma) | –0.01 | –0.62 | 1.92 |
| Fraction unbound (plasma) | 0.29 | 0.95 | –1.69 |
| Kidney volume | –1.00 | –0.68 | –1.60 |
| Brain permeability (plasma–interstitial) | 0.90 | 0.96 | 0.68 |
| Brain Fraction vascular | 0.90 | 0.96 | 0.69 |
| Kidney tubular secretion | –0.42 | –0.29 | –0.67 |
| Brain volume | 0.22 | 0.08 | 0.56 |
| Kidney GFR fraction | –0.31 | –0.21 | –0.50 |
| Kidney specific blood flow rate | –0.26 | –0.18 | –0.41 |
| Hematocrit | 0.23 | 0.15 | 0.37 |
| Muscle volume | –0.00 | –0.12 | 0.32 |
| Vf (water, interstitial) | –0.00 | –0.20 | 0.25 |

Parameters with $|S| \geq 0.1$ for AUC or Cmax, or $|S| \geq 0.5$ for CtEnd, are listed; all other screened parameters had smaller coefficients. AUC is the AUC extrapolated to infinity, except [a] for the aztreonam CSF output, for which the AUC over the simulated interval was used. Because log P is negative for both drugs, a positive coefficient for lipophilicity indicates that lower lipophilicity increases exposure. Cmax, maximum concentration; CtEnd, concentration at the end of the simulation; Kp, partition coefficient; Vf, volume fraction.
